# Cell states pre-determine distinctive signaling responses with constrained variability, but cell stress amplifies signaling noise

**DOI:** 10.64898/2026.12.11.773419

**Authors:** Felix V. Kohane, Guocheng Huang, Daniel P. Neumann, Ihuan Gunawan, Timothy J. Mann, Elyssa M. Campbell, Graham Jones, Christine L. Chaffer, John G. Lock

## Abstract

Genetically identical cancer cells routinely respond differently to the same stimuli. Whether these differences are random or are determined by each cell’s pre-existing state is unclear. Using 50-plex cyclic immunofluorescence across five tumor-associated stimuli (EGF, TGF-β, IL-6, TNF-α, IFN-γ), we jointly profiled cell state and phospho-signaling in over 300,000 lung cancer cells. Epithelial-mesenchymal states, far more than cell cycle phase, shaped the magnitude, kinetics, and subcellular routing of signaling across PI3K/AKT, MAPK, JAK/STAT, and TGF-β pathways, in a stimulus-specific manner. Cells sharing a state also responded more uniformly than the population as a whole, so state both specifies and constrains signaling responses. This constraint weakened in stress-associated states and for inflammatory cytokines. Imposing ER, oxidative, genotoxic, or mitotic stress caused increased cell-to-cell signaling variability in most stimulus and readout combinations. Moreover, within stressor-treated conditions, signaling variability most frequently corresponded to stress-marker levels per cell. Signaling variability is therefore a state-dependent, stress-inducible property, pointing to a rapid, non-genetic route by which tumor cells can diversify their responses.

**Highlights:**

- Multiplexed imaging links cell state and signaling across five stimuli and multiple pathways
- Epithelial-mesenchymal states, more than cell cycle phase, pre-tune signaling
- Cells sharing a state respond stereotypically, except in stress-associated states
- Imposed stress causes increased cell-to-cell variability in signaling

**eTOC blurb:** Kohane et al. use multiplexed imaging to show that a cancer cell’s epithelial-mesenchymal state shapes how it responds to growth factors and cytokines, and that cells sharing a state respond alike. However, cellular stress increases cell-to-cell variability in signaling responses, suggesting a rapid, non-genetic way for tumor cells to diversify when challenged.

## Introduction

Isogenic cell populations display marked heterogeneity in their responses to identical stimuli when examined at single-cell resolution^1–3^. This variability has often been attributed to noise arising from the probabilistic nature of molecular reactions^4,5^. Yet emerging evidence now suggests that signaling differences can reflect stable disparities between cells in protein abundance, local context, and phenotype^6–10^. Signaling responses can differ between cells in their strength, kinetics, and subcellular localization^11,12^. These signaling ‘dimensions’ can carry information about ligand identity and concentration^3,13,14^, and alterations in them can drive divergent outcomes, including proliferation, differentiation, and susceptibility to cytotoxic therapies^15–17^.

In cancer, stimulus responses occur within a background of extensive phenotypic diversity, including variation along the epithelial-mesenchymal (E/M) spectrum and asynchronous progression through the cell cycle^18,19^. Moreover, E/M and cell cycle states are substantially controlled by ligand-stimulated signals^20,21^. Yet the converse – whether a cell’s current E/M or cell cycle state predetermines how it will respond to a given stimulus – remains largely undefined^9,22–25^. There are nonetheless good reasons to expect such state-dependent signal pre-determination. The epithelial-mesenchymal transition (EMT) involves extensive remodeling of cell shape, adhesion, cytoskeletal composition, and mechanical tension^26^, widespread changes to the cellular and surface proteome^27^, and reorganization of vesicular trafficking^28,29^, all of which could influence signal transduction. Likewise, cell cycle-associated differences in receptor abundance and trafficking could also alter signaling^30,31^. We recently showed that E/M state predetermines the magnitude, dynamics, and subcellular routing specifically of canonical epidermal growth factor (EGF)-induced signals in A549 lung cancer cells^12^. Whether this generalizes across other stimuli and signaling pathways, and how influential E/M state is compared with cell cycle phase, is unclear.

Beyond the mean response, cell-to-cell variability or ‘noise’ appears to be a meta-property that can itself be regulated at the scale of a cell population^32^. For instance, cellular stress can increase mutation rates through a switch to error-prone DNA repair or replication^33,34^, while elevated transcriptional variability accompanies tumor progression and drug resistance^35,36^. Amplification of noise in the genomic and transcriptomic layers of cellular information processing is consistent with bet-hedging strategies that diversify phenotypes under selective pressure^37^. If cell state determines how a cell interprets a stimulus, cells sharing a state should respond uniformly. Whether this constraint holds across states, and whether such uniformity is relaxed under stress to amplify variability in acute phospho-signaling responses, has not been tested, in part because it requires concurrent measurement of multimolecular cell state features and multiple signaling pathways, at subcellular resolution and sufficient throughput.

To address these questions, we combined a systematic stimulation and time course array with deep molecular sampling through cyclic immunofluorescence (CycIF) to jointly measure cell state and phospho-signaling in single lung cancer cells exposed to five tumor-associated stimuli: EGF, transforming growth factor-beta (TGF-β), tumor necrosis factor-alpha (TNF-α), interleukin-6 (IL-6), interferon-gamma (IFN-γ). We find that E/M states, much more than cell cycle phase, organized the magnitude, kinetics, and subcellular routing of signaling across PI3K/AKT, MAPK, JAK/STAT, and TGF-β pathways. Cells sharing a state responded more uniformly than the population as a whole, but this constraint weakened in stress-associated states and after stimulation with inflammatory cytokines. Imposing endoplasmic reticulum (ER), oxidative, genotoxic, or mitotic stress increased signaling variability in most stimulus and readout combinations. Together, these findings identify signaling variability or ‘noise’ as a state-dependent, stress-inducible meta-property of cancer cell populations.

## Results

### A multiplexed stimulation array resolves cell state and signaling in the same cells

To expand the range of E/M heterogeneity in the A549 non-small cell lung cancer (NSCLC) model, we used two previously characterized single-cell clones with epithelial-like or mesenchymal-like characteristics^38^ (Figure 1A). The epithelial-like clone was reported to express high E-cadherin and low N-cadherin expression, while the mesenchymal-like clone displayed elevated SNAI1/2, TWIST1, N-cadherin, and TGFB2 as well as reduced E-cadherin. Immunofluorescence imaging and single-cell resolved marker intensity measurement herein confirmed higher mean E-cadherin and cytokeratin in Epi-like cells, with higher N-cadherin and vimentin in Mes-like cells, but also revealed broad, overlapping expression level distributions across these clones (Figures S1A and S1B). Variability within each clone was many times greater than the difference between clone means. Pooling data from both clones thus extends the range of E/M states available for analysis rather than defining two distinctive cell populations.

**Figure 1.**
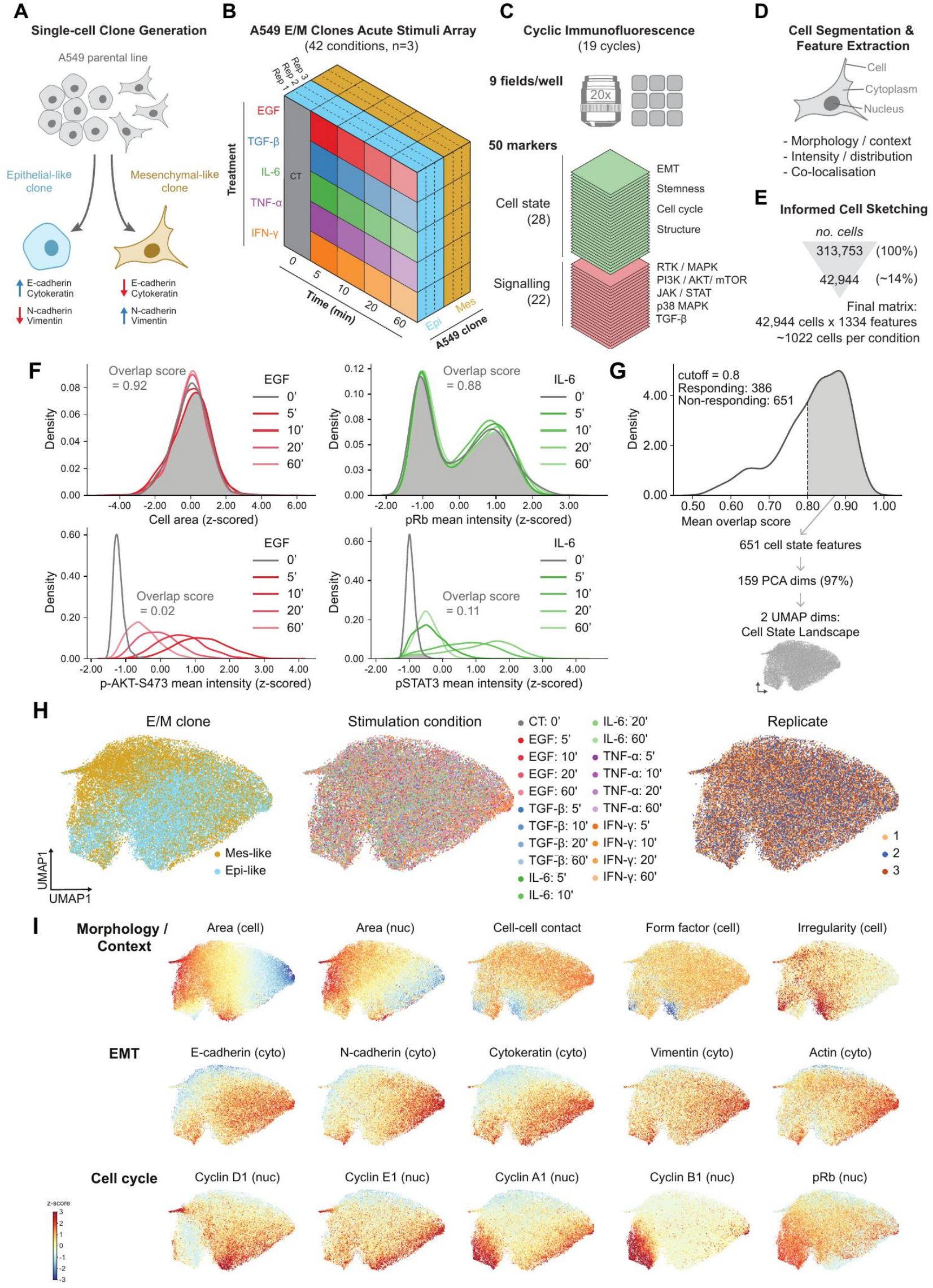
A multiplexed stimulation array resolves cell state and signaling in the same cells. (A) Epithelial-like (C4) and mesenchymal-like (C13) single-cell clones derived from parental A549 cells. (B) Stimulation array: both clones were serum-starved for 24 h and stimulated with EGF, TGF-β, IL-6, TNF-α, or IFN-γ for 0, 5, 10, 20, or 60 min (42 conditions; n = 3 biological replicates). (C) CycIF across 19 imaging rounds quantified 28 cell state and 22 signaling markers. (D) Cells were segmented into nuclear, cytoplasmic, and whole-cell compartments, and 1,334 features describing morphology, context, intensity, spatial distribution, and co-localization were extracted per cell. (E) Kernel herding selected 42,944 representative cells from 313,753. (F) Distributions of stable features (cell area, p-Rb) and responsive features (p-AKT-S473 after EGF, p-STAT3 after IL-6) across timepoints, with overlap scores. (G) Mean overlap scores across the 1,037 scored features; features with scores of at least 0.8 (n = 651) were classified as stable cell state features and used to build the state landscape (159 principal components, 97% of variance; UMAP). (H) State landscape colored by clone, stimulation condition, and replicate. (I) State landscape colored by selected stable features (see Figure S2B for further features). Intensities are log_2_-transformed and z-scored. nuc, nuclear; cyto, cytoplasmic; NC, nuclear-to-cytoplasmic ratio; RD, radial distribution ratio (inner/outer cytoplasm).

We exposed both clones to five acute stimuli, EGF, TGF-β, IL-6, TNF-α, and IFN-γ, for 5, 10, 20, or 60 min after 24 h of growth factor deprivation, yielding 42 conditions, each with three biological replicates (Figure 1B). These ligands are secreted into the tumor microenvironment by cancer, stromal, and immune cells and engage PI3K/AKT, MAPK, JAK/STAT, and TGF-β/SMAD pathways^39–42^. CycIF^43^ across 19 imaging cycles labeled, imaged (confocal microscopy) and quantified 28 cell state markers covering EMT, stemness, cell cycle, and subcellular structures, as well as 22 signaling proteins from the RTK/MAPK, PI3K/AKT, JAK/STAT, p38/MAPK, and TGF-β pathways (Figure 1C; Figure S2A; Table S1). Image segmentation of single cells into nuclear, cytoplasmic, and whole-cell compartments yielded 1,334 features per cell describing cell morphology and spatial context, as well as marker intensity and subcellular distribution (Figure 1D). Quality control removed mitotic, multinucleated, and mis-segmented cells as well as those that detached during the cyclic immunofluorescence protocol (Figures S3A-S3E). Selected markers were repeat-labeled and re-imaged in two separate cycles, giving highly concordant measurements that confirm biology is well preserved throughout cycling (Pearson r = 0.99; Figure S3F). To ensure equality in subsequent analyses and because the neighborhood-based analyses that follow scale poorly with cell number, we applied kernel herding^44^ to select 42,944 representative cells from 313,753 (approximately 1,022 per condition) (Figure 1E). Notably, this approach preserves rare phenotypes better than random subsampling.

The 0-60 min acute signal-stimulation window assessed herein is approximately an order of magnitude shorter than the time needed to induce EMT marker changes in A549 cells^45^. Accordingly, stimulus responses reflect pre-existing cell states rather than stimulus-induced cell state-changes. We leveraged this time-scale distinction to separate pre-existing states from acute responses by identifying quantitative features that did not change with stimulation. Following Kramer et al.^9^, we quantified the overlap between feature distributions in control and stimulated conditions (Figure 1F). Features such as cell area and p-Rb intensity showed high overlap across stimuli, consistent with stability over short timescales, whereas p-AKT-S473 and p-STAT3 showed low overlap after EGF and IL-6, respectively, as expected given their dynamic signaling functions. We scored 1,037 morphology, context, and cell state marker features, excluding phospho-signaling readouts, which were analyzed separately as stimulus responses. Features with a mean overlap score of at least 0.8 across treatments (n = 651) were classified as stable cell state features, and the remaining 386 were classified as responsive and excluded from defining the cell state landscape (Figure 1G; Table S2). Principal component analysis (PCA) and UMAP of the stable features produced a cell state landscape in which the epithelial- and mesenchymal-like clones separated modestly while stimuli conditions and experimental replicates were thoroughly mixed (Figure 1H). These results confirmed that the landscape is stimulation-invariant and that the experiment is well-replicated. Color-coding cells within the cell state landscape by individual features revealed structured variation in morphology, EMT markers, cell cycle markers, and transcriptional regulators across the landscape (Figure 1I; Figure S2B).

### E/M identity and cell cycle phase are discernible axes of cell state

To resolve cell cycle position, we embedded intensity features of seven cell cycle markers (Cyclins D1, E1, A1, and B1, p-Rb, p21, and DAPI) with PHATE^46^ and fitted a pseudotime trajectory^47^ (Figures 2A-2C). Smoothed marker trends recapitulated canonical transitions: rising Cyclin E1 and p-Rb marked the G_1_/S transition, and declining Cyclin E1 with increasing Cyclin B1 marked the S/G_2_ transition. We used these inflection points to assign each cell to G_1_, S, or G_2_ (Figure S4A). Projected onto the state landscape, cell cycle phase occupied distinct regions (Figure 2D), and phase composition was unchanged by stimulation (Figure S4B).

**Figure 2.**
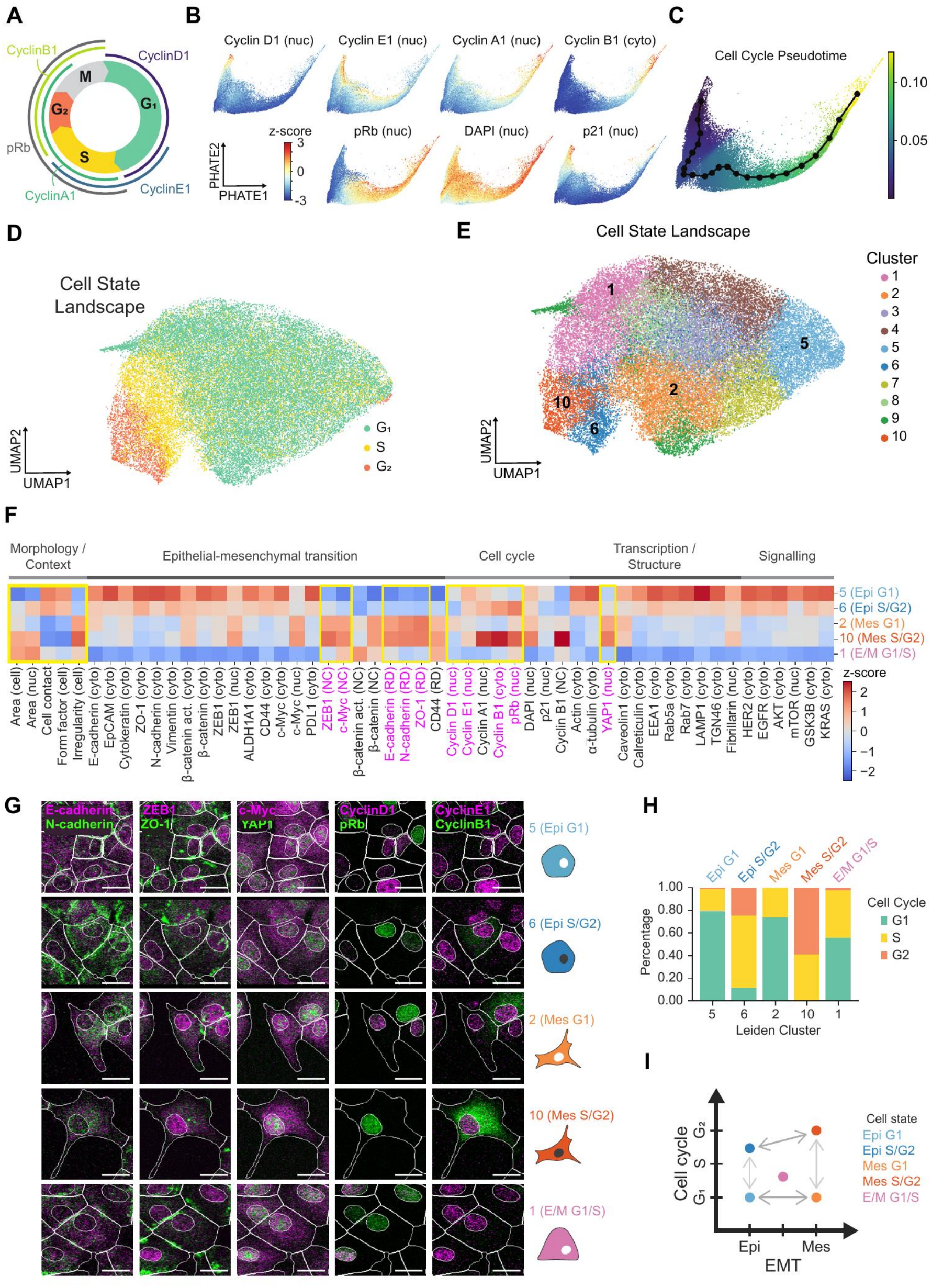
E/M identity and cell cycle phase are separable axes of cell state. (A) Cell cycle markers used to resolve cell cycle position. (B) PHATE embedding of cell cycle marker features colored by selected markers. (C) Fitted principal curve and cell cycle pseudotime. (D) Cell cycle phase projected onto the state landscape. (E) Leiden states on the state landscape. (F) Mean expression of state features in five focal states, grouped by morphology/context, EMT, cell cycle, transcription/structure, and signaling. Highlighted features are shown in (G). (G) Representative cells from each focal state. Scale bars, 20 µm. (H) Cell cycle phase composition of the focal states. (I) Schematic of the five focal states along E/M and cell cycle axes.

Leiden clustering of the stable cell state feature space yielded an optimum of ten states that were robust across a range of clustering resolutions and well mixed across stimulation conditions (Figure 2E; Figures S5A-S5C). We herein focus primarily on five cell states that span the E/M and cell cycle axes (Figures 2F-2I; Figures S5D and S5E). Epithelial-like states (Epi-G_1_ and Epi-S/G_2_) comprised small, rounded, densely packed cells with membrane-localized E-cadherin, EpCAM, ZO-1, and N-cadherin and low nuclear-to-cytoplasmic ZEB1. Mesenchymal-like states (Mes-G_1_ and Mes-S/G_2_) comprised large, irregular, isolated cells with nuclear ZEB1, c-Myc, and YAP1 and internalized E-cadherin, N-cadherin, and EpCAM. Within each E/M class, the two states differed mainly by cell cycle phase (Figure 2H). A fifth state (E/M-G_1_/S) comprised large, moderately adherent cells with globally low marker expression that aligned with neither epithelial nor mesenchymal identity. Consistent with an overall tendency towards a spectrum of hybrid E/M states in A549 cells^48,49^, single-cell protein expression often departed from canonical expectations; for example, cells with high E-cadherin also expressed N-cadherin.

### E/M state, more than cell cycle phase, tunes signaling magnitude and kinetics

We first summarized each signaling response by its peak magnitude and the time at which it peaked (Figure 3A). Considering aggregate responses of the entire cell population, the stimulation array resolved stimulus-specific differences in signaling magnitude and timing (Figure 3B). EGF activated the PI3K/AKT/mTOR pathway, with delayed peaks for downstream p-mTOR and p-S6, consistent with canonical dynamics and the known topology of this pathway^50–52^. Several markers, including p-AKT-T308, p-mTOR, and p-S6, were also activated by other stimuli, whereas p-SMAD2/3 responded only to TGF-β.

**Figure 3.**
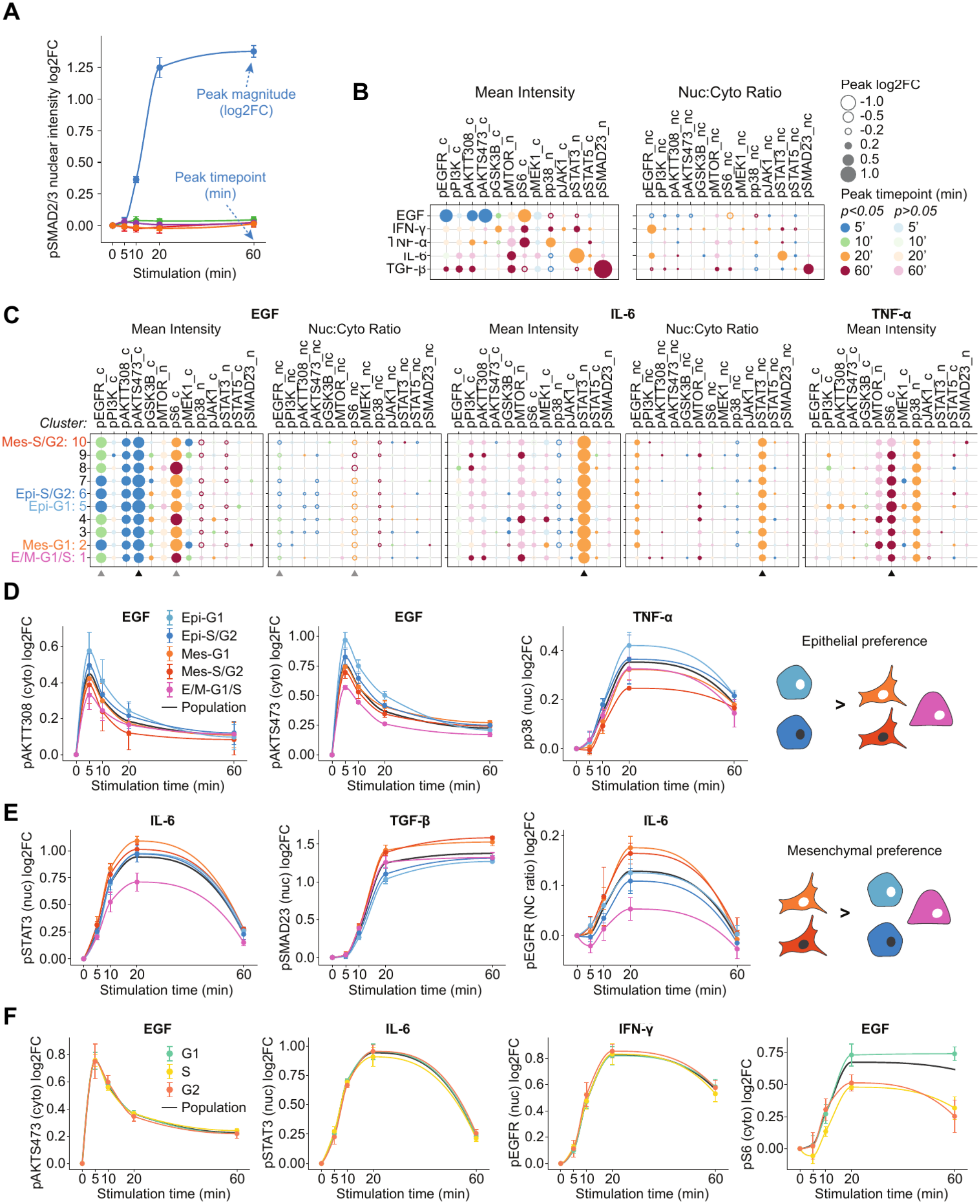
E/M state, more than cell cycle phase, tunes signaling magnitude and kinetics. (A) Definition of peak magnitude (log_2_ fold change from control) and peak timepoint, illustrated with nuclear p-SMAD2/3 after TGF-β. (B) Peak magnitude (dot size) and timing (color) for each signaling feature and stimulus across the population. Faded dots, p > 0.05 (two-tailed one-sample t test on replicate means at the peak timepoint; n = 3). (C) As in (B), resolved by Leiden state for EGF, IL-6, and TNF-α. (D) Responses stronger in epithelial-like states: p-AKT-T308 and p-AKT-S473 after EGF and p-p38 after TNF-α. (E) Responses stronger in mesenchymal-like states: p-STAT3 after IL-6, p-SMAD2/3 after TGF-β, and the p-EGFR nuclear-to-cytoplasmic ratio after IL-6. (F) Selected responses grouped by cell cycle phase. In (D)-(F), points show means ± SD of replicate means (n = 3); lines show PCHIP interpolation; black lines show the population.

Resolving responses by cell state then revealed pre-determination of substantial differences in signaling magnitude and signaling kinetics (Figure 3C). For example, Epi-G_1_ cells showed a stronger and faster p-EGFR response to EGF, peaking at 5 min, whereas E/M-G_1_/S cells showed a markedly weaker and delayed response (Figure S6A). This blunted response propagated to downstream p-AKT and p-MEK, consistent with high-fidelity temporal transmission through proximal network nodes^53,54^. State also shaped timing: p-S6 peaked strongly but transiently after EGF in state 7, whereas state 4 showed a modest response sustained from 20 to 60 min (Figure S6B). Grouping states by cell state landscape-defined E/M identity revealed two patterns. p-AKT-T308 and p-AKT-S473 after EGF and p-p38 after TNF-α were stronger in epithelial-like than in mesenchymal-like states, irrespective of cell cycle phase (Figure 3D). Conversely, p-SMAD2/3 after TGF-β and p-STAT3 and nuclear p-EGFR after IL-6 were stronger in mesenchymal-like states (Figure 3E; Figure S6C). Responses of these readouts compared between the underlying epithelial-like and mesenchymal-like cell clones are shown in Figures S1C-S1F.

Surprisingly, grouping cells by cell cycle phase alone did not reproduce this pre-determined variation for most responses (Figure 3F). The only substantial exception was p-S6 after EGF stimulation, which was notably lower in S and G_2_ than in G_1_ cells. This is consistent with maximal p70S6K activation in early G_1_^55^ and with p-S6 being the phospho-protein best explained by cell cycle position in previous work^25^.

### E/M state reroutes activated signaling components between subcellular compartments

Stimulus identity was not only encoded in the magnitudes and kinetics of signaling responses, but also in the subcellular locations where signaling occurred and how these changed over stimulus-time. EGF promoted rapid membrane recruitment of p-EGFR followed by cytoplasmic punctate accumulation, whereas IL-6 and IFN-γ unexpectedly increased the nuclear-to-cytoplasmic ratio of p-EGFR (Figures 4A and 4B). Nuclear EGFR and its crosstalk with STAT3 are implicated as a resistance mechanism to EGFR-targeted therapies^56^, but EGFR translocation has been described after stimulation with EGF, TGF-α, or betacellulin^57^, ionizing radiation^58,59^, or EGFR-targeted antibodies^60,61^, and not, to our knowledge, downstream of IL-6 or IFN-γ. As expected, p-SMAD2/3 accumulated in the nucleus after TGF-β but not after TNF-α (Figure S6D).

**Figure 4.**
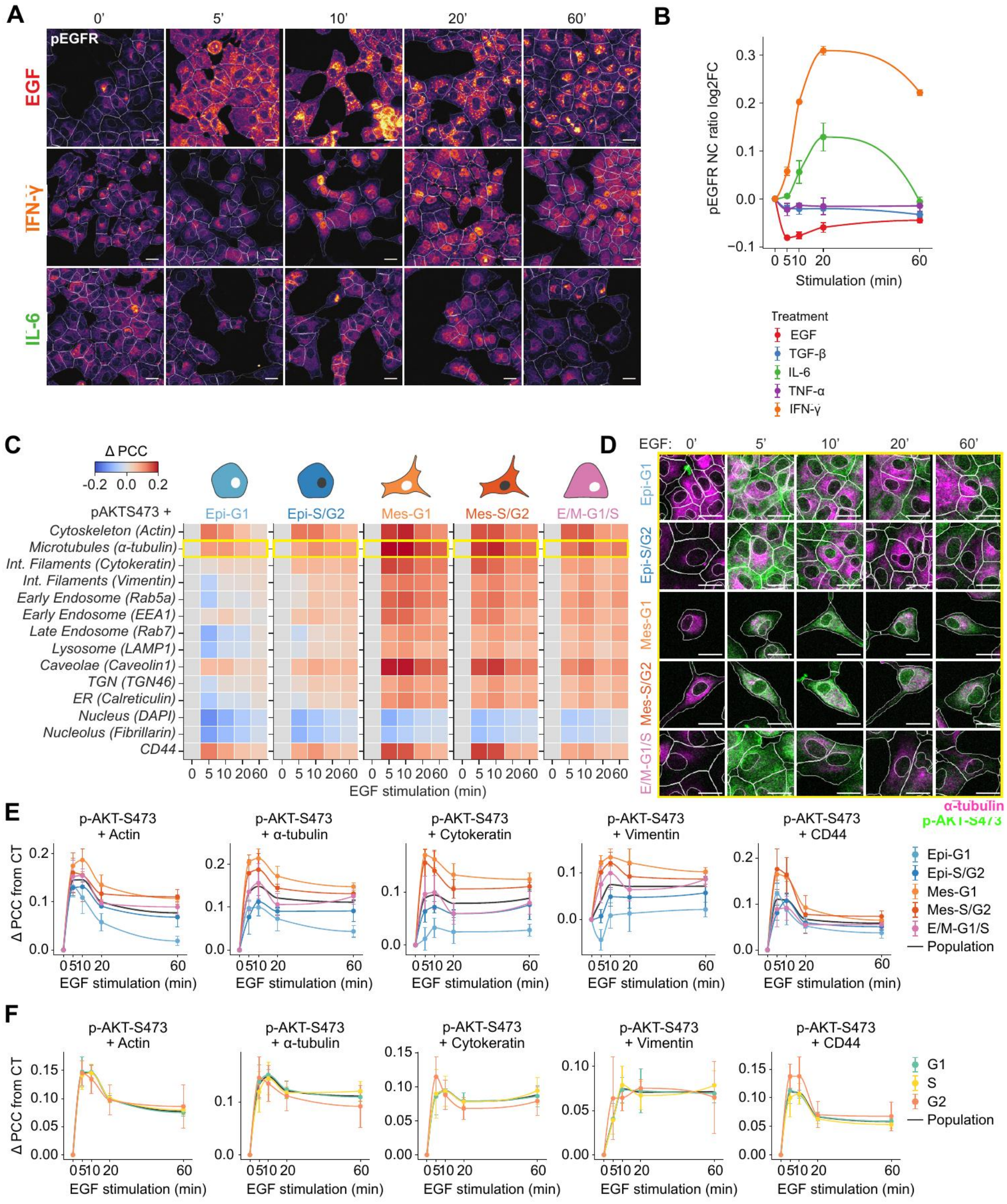
E/M state reroutes activated signaling components between subcellular compartments. (A) Representative p-EGFR images after EGF, IFN-γ, and IL-6 stimulation. Scale bars, 20 µm. (B) p-EGFR nuclear-to-cytoplasmic ratio (log_2_ fold change from control) over time for each stimulus. Mean ± SD of replicate means (n = 3). (C) Change in pixel-level Pearson correlation coefficient (ΔPCC) from control between p-AKT-S473 and subcellular markers after EGF, by state. (D) Representative cells showing p-AKT-S473 (green) and α-tubulin (magenta) after EGF, by state. Scale bars, 20 µm. (E) ΔPCC time courses for p-AKT-S473 with actin, α-tubulin, cytokeratin, vimentin, and CD44 after EGF, by state. (F) As in (E), by cell cycle phase. In (E) and (F), points show means ± SD of replicate means (n = 3).

To compare localization between states, we quantified pixel-level Pearson correlation coefficients (PCC) between each phospho-signal and co-labeled cytoskeletal, endomembrane, and organelle markers (Figure S7). After EGF, p-AKT-S473 co-localization with α-tubulin, actin, cytokeratin, vimentin, and the membrane glycoprotein CD44 increased more in mesenchymal-like than in epithelial-like states (Figures 4C-4E), consistent with the ruffle-associated AKT we previously observed in mesenchymal-like A549 cells^12^. Grouping by cell cycle phase revealed much less variation (Figure 4F).

IL-6 also promoted nuclear co-localization of p-EGFR and p-STAT3, with state-dependent kinetics (Figures S6E and S6F). At 5 min, nuclear co-localization decreased in all states, likely reflecting transient membrane recruitment of p-EGFR. By 10 min, mesenchymal-like and E/M-G_1_/S cells showed increased nuclear co-localization while epithelial-like cells continued to decline, and at 20 min Mes-S/G_2_ cells showed the highest values. Nuclear EGFR can act as a transcriptional co-factor with STAT3^62^, and EGFR/STAT3 signaling induces the EMT transcription factor TWIST1^63^. These data suggest that mesenchymal-like cells are poised to route cytokine signals through this axis.

### Cell states constrain signaling variability, except in stress-associated states

The analyses above compare average signaling responses between states. If cell states canalize signaling, responses should also vary less within a state than across the whole cell population. Alternatively, some states might support more diverse responses. We therefore focused on 24 stimulus-signal combinations with clear responses (Figure 3B). For each, we compared the coefficient of variation (CV) within each state with that of the whole cell population at each timepoint, using 50 bootstrap resamples (Figures 5A-5E).

**Figure 5.**
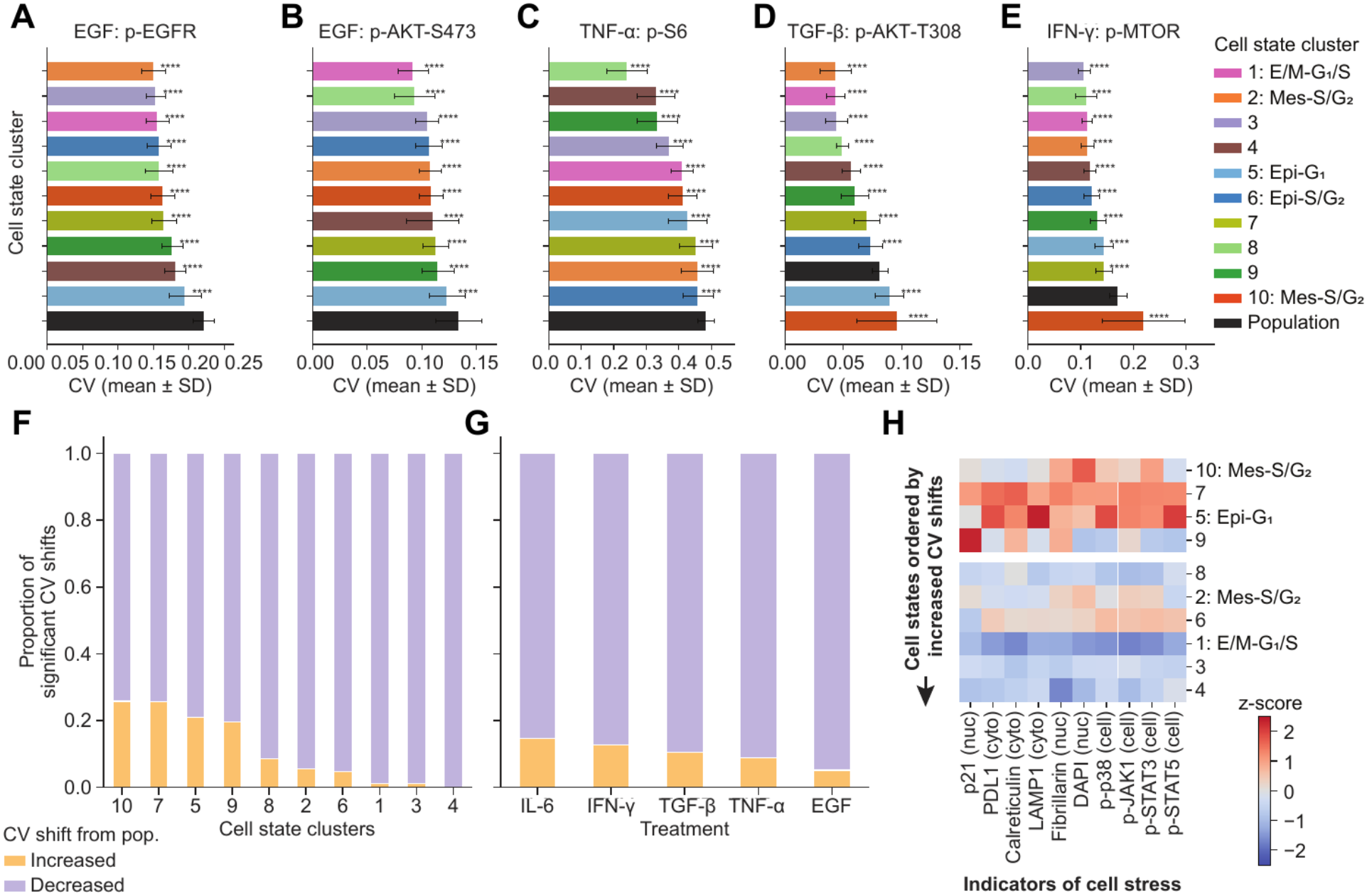
Cell states constrain signaling variability, except in stress-associated states. (A-E) Coefficient of variation (CV) of example signaling readouts within each Leiden state and in the population: p-EGFR after EGF (A), p-AKT-S473 after EGF (B), p-S6 after TNF-α (C), p-AKT-T308 after TGF-β (D), and p-mTOR after IFN-γ (E). CV was computed on raw intensities; bars show mean ± SD over 50 bootstrap resamples of single cells. Asterisks show one-sample t tests on the bootstrap distribution of the CV difference from the population, so n reflects resamples rather than biological replicates. (F) Share of significant CV shifts per state (all readouts, stimuli, and timepoints) that were increases (orange) or decreases (purple) relative to the population. (G) As in (F), by stimulus. (H) Basal levels of stress-associated markers in states ordered by the proportion of comparisons with increased CV (z-scored).

As anticipated, most states showed reduced variability for a given stimulus-signal combination than the total population (Figures 5A-5E), indicating that state identity tends to constrain signaling responses. Yet, a subset of states, notably Mes-S/G_2_ (state 10), Epi-G_1_ (state 5), and states 7 and 9, were enriched for increases in variability (Figure 5F). These increases were most pronounced after IL-6 and IFN-γ stimulation (Figure 5G).

Although the 50-plex antibody panel deployed in this experiment was not designed to measure cellular stress, several markers report stress-associated processes. Elevated p21 and PD-L1 are linked to DNA damage and inflammatory responses^64–66^. Increased calreticulin, LAMP1, and fibrillarin suggest ER stress, autophagy or senescence, and nucleolar deregulation, respectively^67–69^. Strikingly, cell states in which a larger share (∼20-25%) of significant variability shifts were increases (states 10, 7, 5, 9; Figure 5F) also showed higher basal levels of stress markers (Figure 5H). Conversely, states that did not amplify signaling variability relative to the entire cell population (states 4, 3, 1) did not show evidence of stress. Signaling variability is therefore not uniform across cell states but is elevated in states with stress-associated features. This raised the possibility that stress relaxes the constraint that state places on signaling, or in other words, that stress may cause increased signaling ‘noise’.

### State and signaling manifolds align, but less so for inflammatory stimuli

The univariate measures of signaling-response explored thus far do not capture the coordinated, multivariate nature of signaling. We therefore asked whether cells that are adjacent in high-dimensional cell state space are also adjacent in a high-dimensional signaling space defined by all signaling readouts and timepoints. In other words, we asked whether cells in similar states also signal similarly. We re-clustered the treatment-invariant cell state space at greater granularity (69 clusters), retained only clusters that contained a balanced mixture of all stimuli and timepoints (51 clusters), averaged state and signaling profiles within each cluster, and compared the neighborhood structure of the resulting state and signaling manifolds using co-ranking metrics^70^ (Figure 6A; Figure S8). For EGF, the state and signaling manifolds showed strong correspondence, whereas IL-6 showed weaker alignment (Figures 6B-6F). Indeed, across 200 random initializations of manifold embedding, EGF, TNF-α, and TGF-β showed the strongest alignment and IL-6 and IFN-γ the weakest (Figures 6G-6I). Using cell cycle features alone reduced alignment to near chance, whereas EMT features alone matched or exceeded the full feature set for EGF and TGF-β (Figure 6J). Thus, cell state, and E/M states in particular, align with multivariate signaling responses. Yet this alignment is weakest for the same inflammatory cytokines that elicited amplified signal variability.

**Figure 6.**
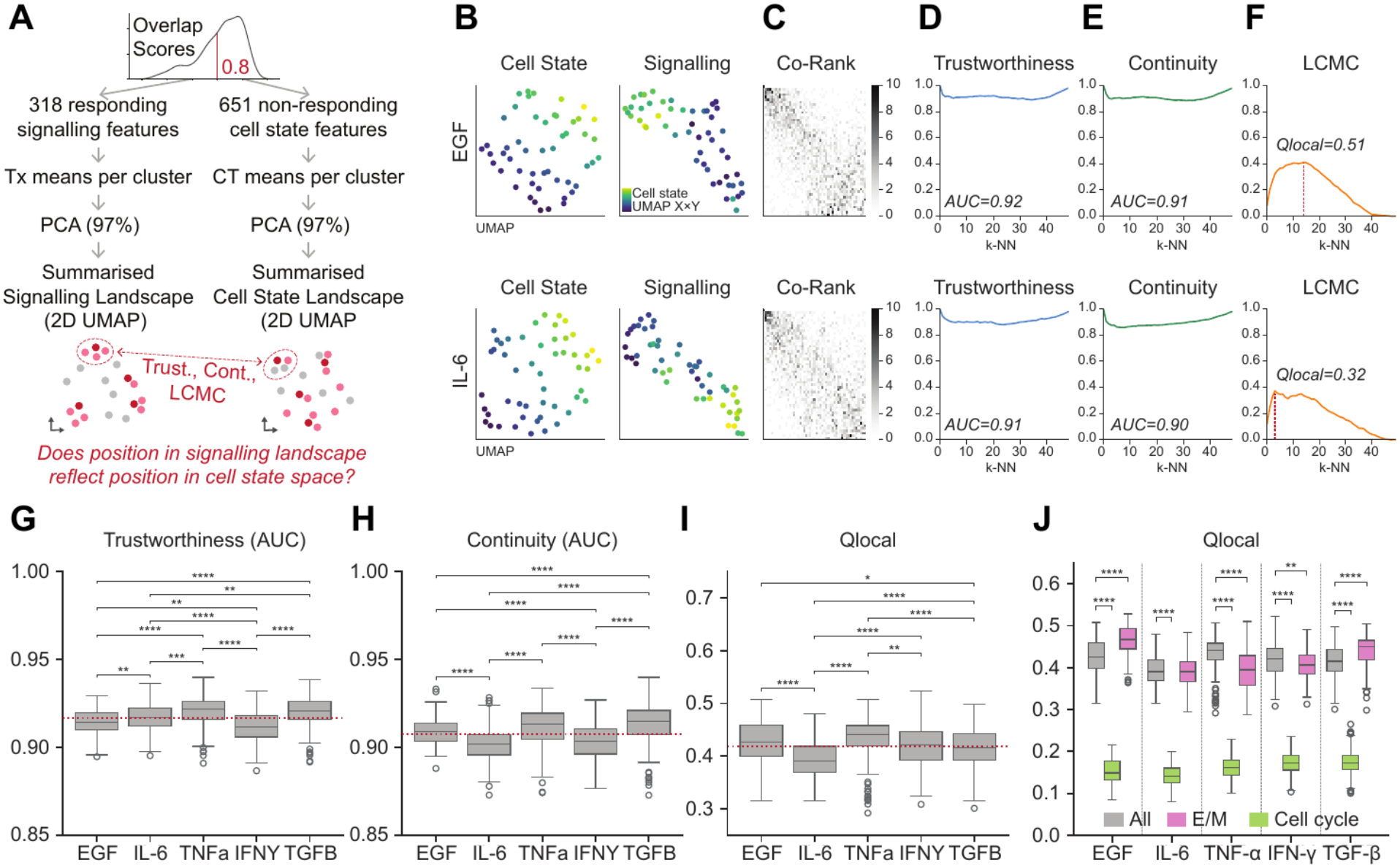
State and signaling manifolds align, less so for inflammatory cytokines. (A) Schematic: high-resolution states were summarized by their mean stable state features (control cells) and by their mean responses of 318 responsive signaling features, each summary was embedded, and neighborhood preservation between the state and signaling embeddings was measured. (B) State and signaling embeddings for EGF (top) and IL-6 (bottom), colored by position in the state embedding. (C) Co-ranking matrices. (D-F) Trustworthiness, continuity, and local continuity meta-criterion (LCMC) as a function of neighborhood size (k), with areas under the curve (AUC) and Q_local_. (G-I) Trustworthiness AUC, continuity AUC, and Q_local_ by stimulus across 200 random initializations. Dotted lines, mean across stimuli. (J) Q_local_ by stimulus for state embeddings built from all stable features, EMT features only, or cell cycle features only. Boxes show median and interquartile range across initializations. Asterisks show t tests across initializations, which are not independent samples.

### Imposed stress causes amplified signaling variability

The association between stress-linked states and signaling variability is thus far only correlative. To test whether stress can cause increased signaling variability, we treated both A549 clones (in triplicate) with one of four stressors chosen to sample distinct stress-inducing mechanisms: thapsigargin (ER stress; 1 h), menadione (oxidative stress; 1 h), doxorubicin (DNA damage; 24 h), or docetaxel (microtubule stabilization and mitotic stress; 24 h), or with DMSO vehicle for the same duration. Following stress-treatment washout, cells were stimulated with EGF, IL-6, or IFN-γ for durations matching the peak of each response. Cells then underwent cyclic immunofluorescence labeling, imaging and image analysis to quantify 20 markers per cell, including six signaling markers, eight stress-associated markers (p-γH2AX, p-p53, p21, p16, p62, FMRP, BCL2, and Ki67), and six cell state markers (Table S1).

Each stressor shifted stress marker values (relative to its duration-matched vehicle control) as expected given known mechanism-of-action. Thapsigargin lowered cytoplasmic p62 (Cohen’s d = -1.16), menadione increased nuclear p-γH2AX (d = 2.78), while doxorubicin and docetaxel increased nuclear p21 (d = 1.37 and 0.69; Figure 7A). These stress marker shifts were consistent across signaling stimuli (Figure 7B; Figure S9A).

**Figure 7.**
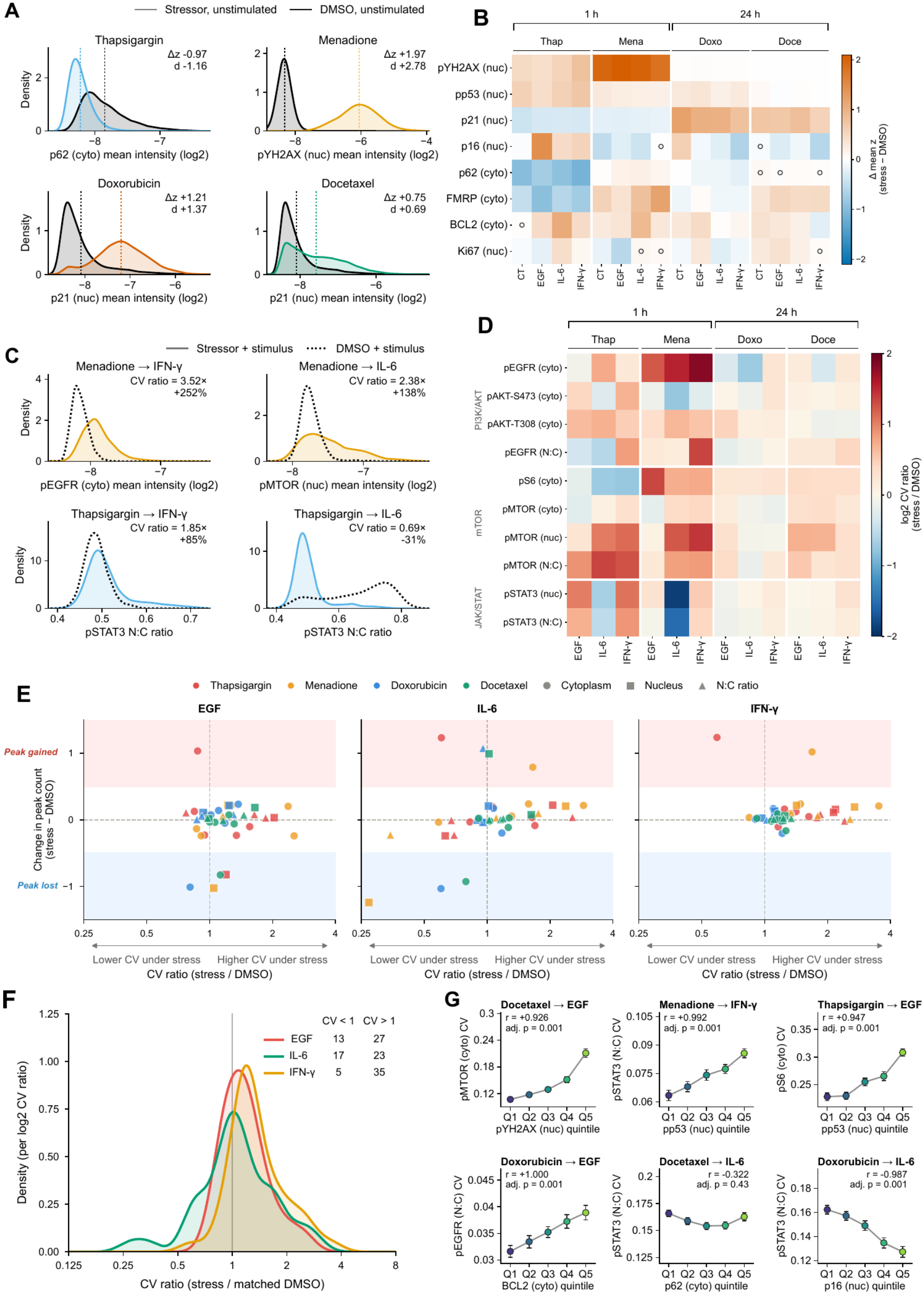
Imposed stress amplifies signaling variability. Epi-like and Mes-like cells were treated with thapsigargin (50 µM, 1 h), menadione (50 µM, 1 h), doxorubicin (100 nM, 24 h), docetaxel (2 nM, 24 h), or DMSO for the same duration, then left unstimulated (CT) or stimulated with EGF (10 min), IL-6 (20 min), or IFN-γ (60 min). Each stressor is compared with its duration-matched DMSO control (1 h for thapsigargin and menadione; 24 h for doxorubicin and docetaxel). Clones and replicate wells are pooled. Arrows in panel titles indicate stressor treatment followed by stimulation. (A) Distribution of the most strongly shifted stress marker for each stressor in unstimulated cells (log_2_ mean intensity), compared with unstimulated DMSO (black). Dashed lines, means. Δz, difference in standardized means; d, Cohen’s d. (B) Difference in mean standardized stress-marker intensity (stress minus DMSO) for each stressor and stimulus. Open circles, adjusted p ≥ 0.05 (two-sided Mann-Whitney U test with Benjamini-Hochberg correction across the eight stress markers within each stressor and stimulus). (C) Example signaling distributions in stimulated cells: stressor plus stimulus (solid, colored) and duration-matched DMSO plus the same stimulus (black, dotted), labeled with the stress-to-DMSO CV ratio. (D) log_2_ CV ratio (stress/DMSO) for ten signaling readouts, four stressors, and three stimuli. CVs are means over 50 bootstrap resamples. (E) Change in the number of distribution peaks (stress minus DMSO) against CV ratio for each combination of stressor, stimulus, and readout. Symbols indicate compartment; small vertical offsets within each row reflect the change in mean log_2_ signal and are for display only. (F) Density of CV ratios by stimulus, pooling stressors and readouts, with counts of combinations with CV ratio below and above 1. (G) Signaling CV across stress-marker quintiles within stressed, stimulated wells for six pathway-matched combinations, four with increasing, one with no, and one with decreasing CV. Points, CV within each quintile; error bars, bootstrap SE (2,000 resamples of cells within each quintile). r, Pearson correlation between quintile rank and CV; adj. p, two-sided permutation test on the slope of CV across quintiles (2,000 permutations) with Benjamini-Hochberg correction across 960 combinations of stressor, stimulus, stress marker, and readout. Y-axes do not start at zero.

We then compared the CV of each signaling readout between stressed and vehicle-treated cells (Figures 7C and 7D; Figure S9B). Stress increased the CV in 85 of 120 combinations of drug, stimulus, and readout. The largest increases followed the 1 h stressors (median log_2_ CV ratio, 0.46 for thapsigargin and 0.42 for menadione); docetaxel increased CV less but more consistently (25 of 30 combinations; median log_2_ ratio, 0.21), whereas doxorubicin had little net effect (median, 0.03). For example, menadione increased the CV of cytoplasmic p-EGFR after IFN-γ by 3.5-fold (Figure 7C; Figure S10A). Changes in CV were only occasionally accompanied by a change in the number of peaks in the response distribution: 7 of 120 combinations gained and 7 lost a peak (Figure 7E). Where peaks did change, stress could also resolve a population into distinct response modes, as for cytoplasmic p-S6 after thapsigargin (Figure S10B). Increased variability was most consistent after IFN-γ (35 of 40 combinations), compared with EGF (27 of 40) and IL-6 (23 of 40; Figure 7F).

Finally, we asked whether signaling variability tracked cell-to-cell differences in stress marker-levels within stress-induced conditions. We divided stress-induced, signaling-stimulated cells into quintiles of each stress marker and computed the CV of each signaling readout within each ‘stress-level’ quintile. This defined 960 combinations of stressor, stimulus, stress marker, and signaling readout. CV rose with stress-marker level in 558 of the 960 combinations (58.1%), most often after IFN-γ (62.5%, compared with 55.0% after EGF and 56.9% after IL-6). CV changed across quintiles more than expected by chance in 548 combinations (334 increasing and 214 decreasing; permutation test, adjusted p < 0.05). Among pathway-matched readouts, CV rose with stress-marker level for p-mTOR after EGF in docetaxel-treated cells binned by p-γH2AX (Pearson r = 0.93) and for the p-STAT3 nuclear-to-cytoplasmic ratio after IFN-γ in menadione-treated cells binned by p-p53 (r = 0.99), whereas other combinations showed no trend or an inverse relationship (Figure 7G). Together, these data show that imposed stress tends to increase cell-to-cell variability in acute signaling responses, and that within stressed populations, more strongly stressed cells often produce more varied signaling responses.

## Discussion

Heterogeneity in signaling across the cells of a tumor is a major impediment to targeted anticancer therapy^15,71–73^. By jointly measuring cell state and signaling across five tumor-associated stimuli and four pathways, we show that pre-existing E/M state, much more than cell cycle phase, organizes how cancer cells respond to signaling stimuli, with state-specific differences in signaling magnitude, kinetics, and subcellular routing. Cells sharing a state respond more uniformly than the population as a whole, so state constrains signaling variability. Yet this constraint is not universal: it weakens in stress-associated states and for inflammatory cytokines, and imposed stress can cause increased signaling variability. These findings extend models in which cellular states condition signal interpretation^8,9,74^, mapping relations to specific E/M and cell cycle states that are pivotal in cancer progression as well as therapy resistance. Moreover, our results highlight signaling variability as an additional tunable, state-dependent dimension of signaling and suggest that stress can modulate this population-level cell property.

The relationship between E/M state and signaling depended on the stimulus-response pair. Epithelial-like cells mounted stronger AKT responses to EGF, whereas mesenchymal-like cells mounted stronger SMAD2/3 responses to TGF-β and STAT3 responses to IL-6. State therefore does not simply reduce variation around a common response; it specifies which signals are emphasized. This aligns with single-cell transcriptomic predictions that mesenchymal-like cells act predominantly as signal receivers in TGF-β networks^23^, and suggests that mesenchymal-like cells are intrinsically primed to respond to EMT-promoting stimuli, potentially stabilizing mesenchymal phenotypes in a feed-forward manner. Such differences may arise without major network rewiring, instead reflecting differences in the levels or sensitivities of components within existing circuits^22^. Mesenchymal-like states in our data were associated with low cell density as well as nuclear ZEB1 and YAP1. Sparse environments enhance SMAD2/3 signaling downstream of TGF-β^75^, and YAP1-ZEB1 interaction is critical for EMT gene expression^76^, providing candidate mechanisms. By contrast, and somewhat unexpectedly, cell cycle phase had very little influence on acute signaling responses, with the exception of p-S6 levels, which integrate upstream growth and nutrient signals and were highest in G_1_. This mirrors the finding that cell cycle trajectories explain little of the variance in phospho-signaling, with p-S6 the most cell cycle-dependent^25^. Stimulus responsiveness therefore appears to be buffered to ensure stability across the cell cycle, consistent with the robustness of core regulatory networks^77^. In combinations, these results imply that E/M states reside above cell cycle phase in a hierarchy of states that condition signaling.

E/M states also influenced where signaling occurred and how it evolved spatiotemporally. Mesenchymal-like cells routed activated AKT to cytoskeletal structures and showed faster nuclear co-localization of p-EGFR and p-STAT3 after IL-6. Nuclear EGFR interacts with STAT3 to regulate genes associated with tumor progression and therapy resistance, including cyclin D1 and iNOS^62,78^, and EGFR/STAT3-driven TWIST1 expression promotes EMT, a proposed mechanism of resistance to EGFR-targeted therapy^63^. The nuclear p-EGFR response to IL-6 and IFN-γ, if confirmed by orthogonal methods, would add cytokines to the known triggers of EGFR translocation and suggests a route by which inflammatory signals could engage this resistance axis preferentially in mesenchymal-like cells. More broadly, spatial routing adds to magnitude and kinetics as dimensions through which signaling encodes information^3,13^, and our data show that this encoding is itself shaped by pre-existing cell state.

Our results reveal signaling variability as a fourth dimension that is regulated by cell state, and that signaling noise is thus a tunable ‘meta-feature’, so-called because it exists not as a specific, localized value associated with one cell, but as a distribution of values spread across a cell population. Within most states, signaling responses were constrained, consistent with sister-cell and repeated-stimulation studies showing that cells with similar molecular content also respond similarly^7,54,79,80^. Remarkably, exceptions to these state-constrained responses are seen with stress-associated states and inflammatory stimuli, where signal variation is often significantly increased. Building on these associations, experimental imposition of drug-induced stress causally confirmed this link: four mechanistically distinct stressors increased signaling variability in the majority of stimulus-signal marker combinations. This was most consistent after IFN-γ. Notably, detailed analysis of signaling level-distributions revealed that in the vast majority of cases, stress-induced signal variability was increased within a single defined distribution (such as a single Gaussian), implying an increase in signaling noise. Only a small number of responses instead revealed stress as causing the emergence of new signaling peaks that might not imply noise, but rather the emergence of new and distinctive signaling outcomes or ‘choices’. The effects of stress on signal variation were further validated by evidence that within stress-treated cell populations, signal variability frequently corresponded with stratified levels of single-cell stress marker expression.

Intriguingly, a causal role for stress in promoting noise across acute signaling responses carries striking parallels to results where stress also increases noise within different layers (e.g. genomic, transcriptomic) of cellular information processing. For instance, in cancer cells, non-genotoxic drugs can trigger a transient mTOR-dependent switch from high-fidelity to error-prone DNA repair^33^, promoting accelerated mutation rates, faster evolution and improved cell population-level survivability. Likewise, elevated gene expression variability (such as via transcriptional bursting) accompanies stress-linked EMT, tumor progression, and drug resistance^35,36^. In microbes, coupling between gene expression noise and growth allows a fraction of cells to adopt stress-tolerant states^37^. Stress-induced amplification of signaling variability may now constitute a novel yet analogous cell population-level ‘bet-hedging’ strategy – diversifying responses such that some cells in a population gain a survival benefit, even as many others may suffer a survival deficit. Yet stress-induced signaling-noise could diversify cell responses on timescales of minutes, rather than over days or weeks as in the cases of transcriptional or genomic noise-induction, respectively. Thus, stress-driven signaling noise could facilitate a first, rapid line of stress adaptation, allowing cells to survive long enough to implement slower but perhaps more sustainable strategies for discovery of survivable configurations under stress.

Importantly, precisely how noise is amplified remains an open question, but given the diversity of stressors, stimuli, signaling markers and cell states implicated here, it seems unlikely that one particular mechanism could be responsible. Rather, we hypothesize that multiple parallel and alternate mechanisms may be involved. For instance, feedback and cooperative interactions can buffer or amplify variability^54,81^, and moderate variability across several components of a signaling network can be sufficient to produce selectable chemoresistance^82^. Along with expanding current results to a wide array of models and incorporating temporal dynamics, the development of this new stress-induced signaling noise paradigm will require determination of the localized, or perhaps more likely, distributed molecular mechanisms by which signaling noise is systemically yet selectively modulated in response to various stressors.

Overall, the findings presented herein have substantial implications for the targeting of signaling in heterogeneous contexts, such as within tumors. Therapies acting on signaling pathways whose responses depend on E/M state may consequently display state-selective effects. Moreover, stress, including stress induced by therapy itself, may diversify signaling responses among surviving cells. Accordingly, models that aim to predict drug responses should incorporate cell state information^83^ and will need to account for state-dependent differences in mean signaling response as well as state-dependent disparities in signal variability.

## Resource availability

### Lead contact

Requests for further information and resources should be directed to and will be fulfilled by the lead contact, John G. Lock.

## Materials availability

A549 clones C4 and C13 are available from the lead contact on request. This study did not generate new unique reagents.

## Data and code availability

Images, single-cell feature tables, and analysis code, including scIDI, will be made available at XXXX. Any additional information required to reanalyze the data reported in this paper is available from the lead contact upon request.

## Acknowledgments

We gratefully acknowledge the use of the Katharina Gaus Light Microscopy Facility (KGLMF), part of the Mark Wainwright Analytical Centre at UNSW, for providing access to advanced light microscopy resources. F.V.K. and I.G. were supported by Australian Government Research Training Program (RTP) Scholarships. F.V.K. received a Top-Up award from SPHERE Cancer CAG and Cancer Institute NSW. C.L.C., I.G. and J.G.L. are supported by the Australian National Breast Cancer Foundation (NBCF) Collaborative Research Accelerator ‘AllClear’ Grant (2024/CRA0020). D.P.N. is supported by a Tour de Cure Pioneering Grant (RSP-573-2024). J.G.L. is supported by a University of New South Wales Scientia Research Fellowship, a Ramaciotti Biomedical Research Award, an ARC Development Project grant (DP170103599), NHMRC Ideas Grants (GNT1184009, GNT2012848, GNT2028506), and a Tour de Cure Pioneering Grant (RSP-547-FY2023).

## Author contributions

Conceptualization, F.V.K., C.L.C., J.G.L.; Methodology, F.V.K., D.P.N., I.G., T.J.M.; Software, D.P.N., F.V.K., I.G.; Investigation, F.V.K.; Formal analysis, F.V.K., G.H.; Resources, E.M.C., G.J.; Writing, original draft, F.V.K.; Writing, review and editing, F.V.K., J.G.L.; Supervision, C.L.C., J.G.L.; Funding acquisition, C.L.C., J.G.L.

## STAR Methods

### Key resources table

| **Reagent or resource** | **Source** | **Identifier** |
|---|---|---|
| **Antibodies (CycIF, fluorophore-conjugated)** |  |  |
| Actin (AF555) | Abcam | Cat# ab208080; clone EPR16769 |
| AKT (AF647) | Merck | Cat# 05-591-647 |
| ALDH1A1 (AF488) | Abcam | Cat# ab195254; clone EP1933Y |
| BCL2 (AF555) | Abcam | Cat# ab313277 |
| c-Myc (AF594) | Abcam | Cat# ab201775 |
| Calreticulin (AF488) | Novus Biologicals | Cat# NBP1-47518488 |
| Caveolin-1 (AF555) | Abcam | Cat# ab212007 |
| CD44 (PE) | Cell Signaling Technology | Cat# 8724 |
| Cyclin A1/A2 (AF488) | Abcam | Cat# ab206746; clone EPR18054 |
| Cyclin B1 (AF555) | Abcam | Cat# AB214381 |
| Cyclin D1 (AF647) | Abcam | Cat# ab190563 |
| Cyclin E1 (AF647) | Abcam | Cat# ab225156 |
| Cytokeratin (AF488) | Thermo Fisher Scientific | Cat# 53-9003-80 |
| E-cadherin (AF488) | Cell Signaling Technology | Cat# 3199; RRID:AB_10691457 |
| EEA1 (AF647) | Abcam | Cat# ab196186; clone EPR4245 |
| EGFR (AF488) | Cell Signaling Technology | Cat# 5616; RRID:AB_10691853 |
| EpCAM (AF555) | Cell Signaling Technology | Cat# 5488 |
| Fibrillarin (AF555) | Abcam | Cat# ab203410 |
| FMRP (AF555) | Abcam | Cat# ab318907 |
| GSK3β (AF555) | Abcam | Cat# ab201738; clone y174 |
| HER2 (AF488) | Bio-Rad | Cat# MCA1788A488; clone ICR55 |
| KRAS (AF555) | Cell Signaling Technology | Cat# 64520 |
| Ki67 (AF488) | Cell Signaling Technology | Cat# 11882 |
| LAMP1 (AF488) | Cell Signaling Technology | Cat# 58996; clone D2D11 |
| mTOR (AF647) | Cell Signaling Technology | Cat# 5048 |
| N-cadherin (AF488) | Cell Signaling Technology | Cat# 81673 |
| p21 Waf1/Cip1 (AF488) | Cell Signaling Technology | Cat# 5487 |
| p16 (AF647) | Abcam | Cat# ab192054 |
| p62 (AF555) | Abcam | Cat# ab203430 |
| p-AKT-S473 (AF647) | Cell Signaling Technology | Cat# 4075; RRID:AB_916029 |
| p-AKT-T308 (AF555) | Cell Signaling Technology | Cat# 77440 |
| PD-L1 (AF555) | Abcam | Cat# ab213358 |
| p-EGFR (AF647) | Abcam | Cat# ab205828 |
| p-GSK3β (AF488) | Cell Signaling Technology | Cat# 14026 |
| p-JAK1 (AF647) | Abcam | Cat# ab311068 |
| p-MEK1 (AF488) | Abcam | Cat# ab309797 |
| p-mTOR (eFluor 660) | Thermo Fisher Scientific | Cat# 50-9718-41 |
| p-p38 MAPK (AF594) | Cell Signaling Technology | Cat# 8632 |
| **Reagent or resource** | **Source** | **Identifier** |
| p-p53 (AF647) | Cell Signaling Technology | Cat# 8695 |
| p-PI3K (AF647) | Cell Signaling Technology | Cat# 8191 |
| p-Rb (AF488) | Cell Signaling Technology | Cat# 4277 |
| p-S6 (RPS6) (AF647) | Cell Signaling Technology | Cat# 4851; RRID:AB_10695457 |
| p-SMAD2/3 (AF647) | BD Biosciences | Cat# 072-670 |
| p-STAT3 (AF488) | Cell Signaling Technology | Cat# 4323; RRID:AB_561299 |
| p-STAT5 (AF647) | Cell Signaling Technology | Cat# 9365 |
| p-γH2AX (AF488) | Cell Signaling Technology | Cat# 9719 |
| Rab5A (AF488) | Abcam | Cat# ab270094 |
| Rab7 (AF647) | Abcam | Cat# ab198337; clone EPR7589 |
| TGN46 (AF488) | Novus Biologicals | Cat# NBP1-49643488 |
| Vimentin (AF647) | BioLegend | Cat# 677807 |
| YAP1 (AF647) | Abcam | Cat# ab225440 |
| ZEB1 (AF488) | Cell Signaling Technology | Cat# 29153 |
| ZO-1 (AF647) | Cell Signaling Technology | Cat# 98225 |
| α-Tubulin (AF488) | Thermo Fisher Scientific | Cat# 322588 |
| β-catenin (active) (AF555) | Merck | Cat# 05-665-555 |
| β-catenin (total) (AF555, conjugated in-house) | Thermo Fisher Scientific | Cat# 71-2700 |
| **Chemicals, peptides, and recombinant proteins** |  |  |
| Recombinant human EGF | Cell Signaling Technology | Cat# 8916 |
| Recombinant human TGF-β1 | R&D Systems | Cat# 240-B |
| Recombinant human IL-6 | R&D Systems | Cat# 7270-IL |
| Recombinant human TNF-α | R&D Systems | Cat# 210-TA |
| Recombinant human IFN-γ | R&D Systems | Cat# 285-IF |
| Thapsigargin | [supplier] | [Cat#] |
| Menadione | [supplier] | [Cat#] |
| Doxorubicin | [supplier] | [Cat#] |
| Docetaxel | [supplier] | [Cat#] |
| DAPI | Sigma-Aldrich | Cat# D9532 |
| Paraformaldehyde, 16% | Electron Microscopy Sciences | Cat# 15710 |
| Triton X-100 | Sigma-Aldrich | Cat# T8787 |
| Bovine serum albumin | Thermo Fisher Scientific | Cat# BP1600-100 |
| **Experimental models: cell lines** |  |  |
| Human: A549 | ATCC | CCL-185; RRID:CVCL_0023 |
| Human: A549 clone C4 (Epi-like) | Parbery, 2019<sup>38</sup> | N/A |
| Human: A549 clone C13 (Mes-like) | Parbery, 2019<sup>38</sup> | N/A |
| **Software and algorithms** |  |  |
| CellProfiler | McQuin et al.<sup>84</sup> | Version 4.2.8; RRID:SCR_007358 |
| Cellpose 2.0 | Pachitariu and Stringer<sup>85</sup> | Version 2.0 |
| BaSiC (Python implementation) | Peng et al.<sup>86</sup>; Lefebvre<sup>87</sup> | PyBaSiC version 1.0.0 |
| OpenCV | Bradski<sup>88</sup> | Version 4.9.0 |
| scanpy | Wolf et al.<sup>89</sup> | Version 1.11.5 |
| scFates | Faure et al.<sup>47</sup> | Version 1.2.4 |
| PHATE | Moon et al.<sup>46</sup> | Version 1.0.11 |
| UMAP | McInnes et al.<sup>90</sup> | umap-learn version 0.5.6 |
| sketchKH | Baskaran et al.<sup>44</sup> | Version 0.1.3 |
| **Reagent or resource** | **Source** | **Identifier** |
| pyDRMetrics | Zhang et al.<sup>70</sup> | Version 0.0.8 |
| scikit-learn | Pedregosa et al.<sup>91</sup> | Version 1.3.0 |
| SciPy | Virtanen et al.<sup>92</sup> | Version 1.15.3 |
| scIDI (single-cell image data integration) | This paper | Available at [XXXX] |
| Analysis code | This paper | Available at [XXXX] |
| NIS-Elements with JOBS | Nikon | Version 6.20.00 |
| **Other** |  |  |
| 384-well glass-bottom plates | Cellvis | Cat# P384-1.5H-N |
| Nikon AXR confocal microscope | Nikon | N/A |
| BioTek 405 washer | Agilent | N/A |

### Experimental model and study participant details

#### Cell lines

A549 cells (male) were purchased from ATCC. Epithelial-like (clone 4, C4) and mesenchymal-like (clone 13, C13) single-cell clones were derived from parental A549 cells by limiting dilution and characterized previously^38^. Briefly, single cells were seeded into 96-well plates at a calculated density of one cell per well, and colonies were expanded and selected on morphological and growth characteristics, including colony uniformity, cell shape, and growth in dense colonies. C4 and C13 were selected based on their relative expression of EMT genes. Cells were cultured in DMEM supplemented with 10% FBS and 1% penicillin/streptomycin in a humidified incubator at 37°C with 5% CO_2_, passaged twice per week, and used at passage 5 after clone generation to minimize genetic drift. Cells were routinely tested for mycoplasma contamination. Cell line identity was not confirmed by STR profiling.

### Method details

#### Acute stimulation

Cells were seeded at 2,500 cells in 100 µL per well in 384-well glass-bottom plates. After 24 h, complete medium was replaced with serum-free medium by gradual dilution, and cells were incubated for a further 24 h. Cells were stimulated with EGF (25 ng/mL), TGF-β (10 ng/mL), IL-6 (40 ng/mL), TNF-α (25 ng/mL), or IFN-γ (25 ng/mL) for 5, 10, 20, or 60 min. Stimulations were staggered so that all timepoints were fixed simultaneously. Unstimulated control (CT) wells were fixed at the same time.

#### Stress experiment

Epi-like and Mes-like cells were seeded at 2,500 cells in 100 µL per well in a 384-well glass-bottom plate. The next day, cells were serum-starved, and 30 min later doxorubicin (100 nM), docetaxel (2 nM), or DMSO vehicle was added for 24 h. The following day, thapsigargin (50 µM), menadione (50 µM), or DMSO vehicle was added for 1 h. All drugs were then washed out, and cells were stimulated with IFN-γ (60 min), IL-6 (20 min), or EGF (10 min), staggered so that all wells, including unstimulated controls, were fixed together 90 min after washout. Each combination of clone, pretreatment, and stimulus was plated in three replicate wells in separate rows of the same plate. Because of a plating error, Epi-like cells did not receive IFN-γ in the 1 h pretreatment arm, so 135 of the 144 planned conditions were obtained, and IFN-γ comparisons under 1 h stress contain Mes-like cells only. Fixation, permeabilization, and CycIF were performed as for the stimulation array. Cells were labeled for 20 markers (Table S1): six signaling readouts (p-AKT-T308, p-AKT-S473, p-EGFR, p-S6, p-mTOR, and p-STAT3), eight stress-associated markers (p-γH2AX, p-p53, p21, p16, p62, FMRP, BCL2, and Ki67), and six cell state markers (E-cadherin, ZEB1, actin, p-Rb, cyclin B1, and cyclin D1).

#### Cyclic immunofluorescence

Cells were fixed with 4% paraformaldehyde (PFA) in PBS for 20 min and permeabilized with 0.1% Triton X-100 in PBS for 10 min at room temperature (RT). CycIF was then performed as described^43,93^ with two modifications: an additional 10 min fixation with 4% PFA after permeabilization to improve cell adherence, and an extra imaging round per day, achieved by adding a 2 h antibody incubation at RT alongside the standard overnight incubation at 4°C. Each cycle consisted of blocking in 4% BSA (1 h, RT), incubation with DAPI and fluorophore-conjugated primary antibodies in 4% BSA (2 h at RT or overnight at 4°C), multichannel imaging, and fluorophore inactivation with 3% hydrogen peroxide and 20 mM sodium hydroxide under LED illumination (1 h, RT). DAPI (5 mg/mL stock) was used at 1:1,500 for 2 h incubations and 1:3,500 for overnight incubations. Washes were done in PBS with a BioTek 405 washer. Antibody dilutions and incubation conditions are listed in Table S1; suppliers and catalog numbers are listed in the key resources table.

#### Microscopy

Images were acquired on a Nikon AXR confocal microscope with resonance scanning at 2,048 × 2,048 pixels using a 20× Plan Apochromat air objective (NA 0.75) and custom NIS-Elements JOBS protocols for automated acquisition. Nine fields (3 × 3) were imaged per well; the stress experiment was imaged at 2× zoom. Focus was maintained with the Perfect Focus System. To minimize registration shifts between cycles, DAPI images from each cycle were compared with those from the first cycle and offsets applied to stage coordinates within the JOBS protocol.

#### Image preprocessing and registration

Raw .nd2 files were converted to maximum intensity projections and saved as 16-bit single-channel TIFF files. Flatfield and darkfield images were estimated for each fluorophore across all cycles with a Python implementation of BaSiC^86,87^ using default parameters and used to correct each image. Cycles were registered to a reference cycle using the DAPI channel: keypoints were detected with SIFT^94^, matched with a brute-force matcher in OpenCV^88^ with a ratio test, and a homography was estimated with RANSAC^95^ (threshold 0.4, 2,000 iterations). The transformation was applied to all channels of the target cycle, and zero-valued borders were trimmed.

#### Segmentation and feature extraction

Nuclei were segmented from DAPI images with a custom Cellpose 2.0 model^85^ fine-tuned from the pretrained “nuclei” model. Whole cells were segmented with a custom model fine-tuned from the pretrained “cell” model on two-channel images of DAPI and a summed image of actin, α-tubulin, total β-catenin, caveolin-1, CD44, and N-cadherin. Each model was trained on 20 to 50 randomly sampled images. Cytoplasm masks were defined by subtracting nuclei from whole cells. CellProfiler^84^ was used to extract morphology, spatial context, intensity, texture, co-localization, and radial distribution features within nuclear, cytoplasmic, and whole-cell masks.

#### Quality control

Data parsing and quality control were performed with scIDI, a custom Python package. Because repeated washes cause variable cell detachment across wells, cells lost during cycling were identified from DAPI signal, which is imaged in every cycle: a t-SNE embedding of 431 DAPI-derived features across cycles was used to identify and exclude cells with DAPI dropout by the final cycle. Multinucleated, mis-segmented, and mitotic cells were excluded with a support vector machine classifier trained on DAPI features. Reproducibility of quantification across cycles was assessed with markers labeled in two separate rounds (p21, cycles 4 and 6; Cyclin B1, cycles 4 and 18).

#### Kernel herding

A representative subset of cells was selected with kernel herding using sketchKH^44^. Features (n = 663, log_2_-transformed intensity and distribution measures of state and signaling markers) were z-score normalized and reduced by PCA to the components explaining 97% of variance. Within each of the 42 conditions, 1,024 cells were selected, giving 43,008 cells; 64 detached or artifactual cells identified on further inspection were removed, leaving 42,944 cells.

#### Feature transformation and batch correction

Intensity features were log_2_-transformed; texture features containing zeros were square-root transformed. To correct replicate-specific shifts while preserving differences between clones, features were adjusted with a control-anchored correction. For feature *f*, clone *c*, and replicate *r*, with *μ_f_*^(*c,r*)^ the mean of *f* in control cells of replicate *r* and clone *c*, and *μ̄_f_*^(*c*)^ the mean across all control cells of clone *c*, the corrected value for cell *i* was

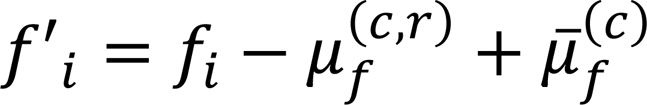

Corrected features were then z-score normalized across the dataset.

#### Stable feature selection

For each feature, distributions in control and each stimulated timepoint were estimated by Gaussian kernel density estimation on a stratified sample of approximately 100,000 cells from the full dataset. The shared area was computed by integrating the pointwise minimum across all density curves, and the overlap score was defined as the shared area divided by the mean area under the curves. Phospho-signaling readouts, texture features, duplicate measurements of markers labeled in two rounds, and DAPI features other than those of the reference cycle were not scored, leaving 1,037 features. Features with a mean overlap score of at least 0.8 across the five stimuli were classified as stable (n = 651); the remainder were classified as responsive (n = 386) and excluded from the state landscape.

#### Dimensionality reduction, pseudotime, and cell cycle phase

For the state landscape, the 651 stable features were reduced by PCA to 159 components (97% of variance) and embedded with UMAP^90^ (20 nearest neighbors). For the cell cycle manifold, 56 intensity features of Cyclins D1, E1, A1, and B1, p-Rb, p21, and DAPI were embedded with PHATE^46^ (k = 20). A principal curve with 23 nodes was fitted with ElPiGraph in scFates^47^ (µ = 0.2, λ = 0.001), cells were soft-assigned to the graph (σ = 0.001, λ = 0.0001), the root was set at the leftmost terminal node, and pseudotime was computed over 100 mapping iterations. Features were modeled along pseudotime with generalized additive models (γ = 1.5). The G_1_/S transition was set at pseudotime 0.05 (rising Cyclin E1 and p-Rb) and the S/G_2_ transition at 0.09 (declining Cyclin E1, rising Cyclin B1).

#### Leiden clustering

A 20-nearest-neighbor graph was built on the state principal components in scanpy^89^, and Leiden clustering was run at resolutions from 0.5 to 1.0 in steps of 0.01. Ten clusters were obtained across a stable range of resolutions. To ensure clusters were not driven by stimulation, the Shannon entropy of stimulation conditions within each cluster was computed at each resolution, and the 10-cluster resolution with the highest mean entropy (0.78) was selected.

#### Signaling response quantification

Mean intensity and nuclear-to-cytoplasmic ratio features of phosphoproteins were log_2_-transformed; co-localization (PCC) features were used untransformed. Within each replicate and state, log_2_ fold changes were computed relative to the replicate-specific control mean, and ΔPCC as the difference from the control mean. Replicate means were averaged for each state and timepoint, and trajectories were interpolated with PCHIP. Peak magnitude was the timepoint with the largest absolute mean response, and its significance was tested with a two-tailed one-sample t test on replicate means against zero.

#### Selection of representative cells

Example cells were selected quantitatively from each group, for example as the cell nearest the group mean or median of a feature, or nearest the group centroid in the state landscape.

#### Signaling variability analysis

Variability was measured as the coefficient of variation (CV; standard deviation divided by the absolute mean) of raw intensities. Analyses were restricted to 24 stimulus-signal combinations with clear responses (Figure 3B). For each combination, timepoint, and Leiden state, cells were resampled with replacement 50 times, drawing equal numbers of cells from each state (the size of the smallest state), and the CV of each state and of the pooled resample (population) was computed. A state was scored as having increased or decreased variability when the CV difference from the population differed from zero by a one-sample t test across resamples (p < 0.05). For each state (Figure 5F) and stimulus (Figure 5G), the proportions of significant shifts that were increases or decreases were reported.

#### Manifold alignment

The state principal components were re-clustered at Leiden resolution 5, yielding 69 clusters. Clusters with treatment entropy below 4 were excluded, leaving 51 clusters (35,344 cells). For each stimulus, stable state features were averaged over control cells within each cluster, and the 318 responsive signaling features (phosphoprotein intensity and co-localization features) were averaged within each cluster at each timepoint and concatenated across timepoints. Both matrices were z-scored, reduced by PCA (97% of variance), and embedded with UMAP. Neighborhood preservation between state and signaling embeddings was assessed with co-ranking matrices using pyDRMetrics^70^, summarized as the areas under the trustworthiness and continuity curves and Q_local_ at the neighborhood size maximizing the local continuity meta-criterion. The pipeline was repeated over 200 random seeds for manifold embedding, and with state embeddings built from all stable features, EMT features only, or cell cycle features only.

#### Stress experiment analysis

Images were processed, segmented, and quality-controlled as described above, giving 98,709 cells. Each stressor was compared with the DMSO control of the same duration within each stimulus, pooling clones and replicate wells. For stress markers, each marker was standardized across all cells, and the difference in mean z-score between treated and control cells was computed for each stimulus; Cohen’s d, computed on raw intensities with a pooled standard deviation, was used to identify the most strongly shifted marker for each stressor in unstimulated cells. Shifts were tested with two-sided Mann-Whitney U tests with Benjamini-Hochberg correction across the eight stress markers within each stressor and stimulus. Distributions were displayed as Gaussian kernel density estimates with Scott’s bandwidth. For signaling variability, the CV of raw intensities was computed for treated and control cells over 50 bootstrap resamples (random seed 42), and the CV ratio was the mean treated CV divided by the mean control CV. The number of peaks in each response distribution was estimated in 50 bootstrap draws of equal numbers of treated and control cells; in each draw, peaks were detected with scipy.signal.find_peaks as local maxima with a prominence of at least 5% of the maximum density on a Gaussian kernel density estimate of log2-transformed single-cell measurements, and the modal count across draws was used. For stress-level analyses, stimulated cells from each stressor were divided into quintiles of log2 intensity for each of the eight stress markers, and the CV of each of the ten signaling readouts was computed within each quintile (960 combinations). Trends were summarized by the Pearson correlation between quintile rank and CV, and the proportion of combinations with a positive correlation was reported. Significance was assessed with a two-sided permutation test on the least-squares slope of CV across quintiles, in which signaling values were shuffled across cells with quintile assignments fixed (2,000 permutations), followed by Benjamini-Hochberg correction across the 960 combinations. Standard errors of quintile CVs were estimated from 2,000 bootstrap resamples of cells within each quintile.

### Quantification and statistical analysis

For the stimulation array, the unit of inference for response magnitudes is the biological replicate (n = 3), with single-cell measurements summarized per replicate before testing. Variability comparisons (Figure 5) and manifold alignment (Figure 6) use bootstrap resamples of cells and random initializations, respectively. Stress experiment comparisons pool replicate wells from a single plate; stress-marker shifts (Figure 7B) and stress-level trends (Figure 7G) were tested with cells as the unit, and other comparisons are reported as effect sizes and counts. Analyses were performed in Python with scanpy, SciPy^92^, and scikit-learn^91^. Software versions are listed in the key resources table.

## Supplemental information

**Figure S1.**
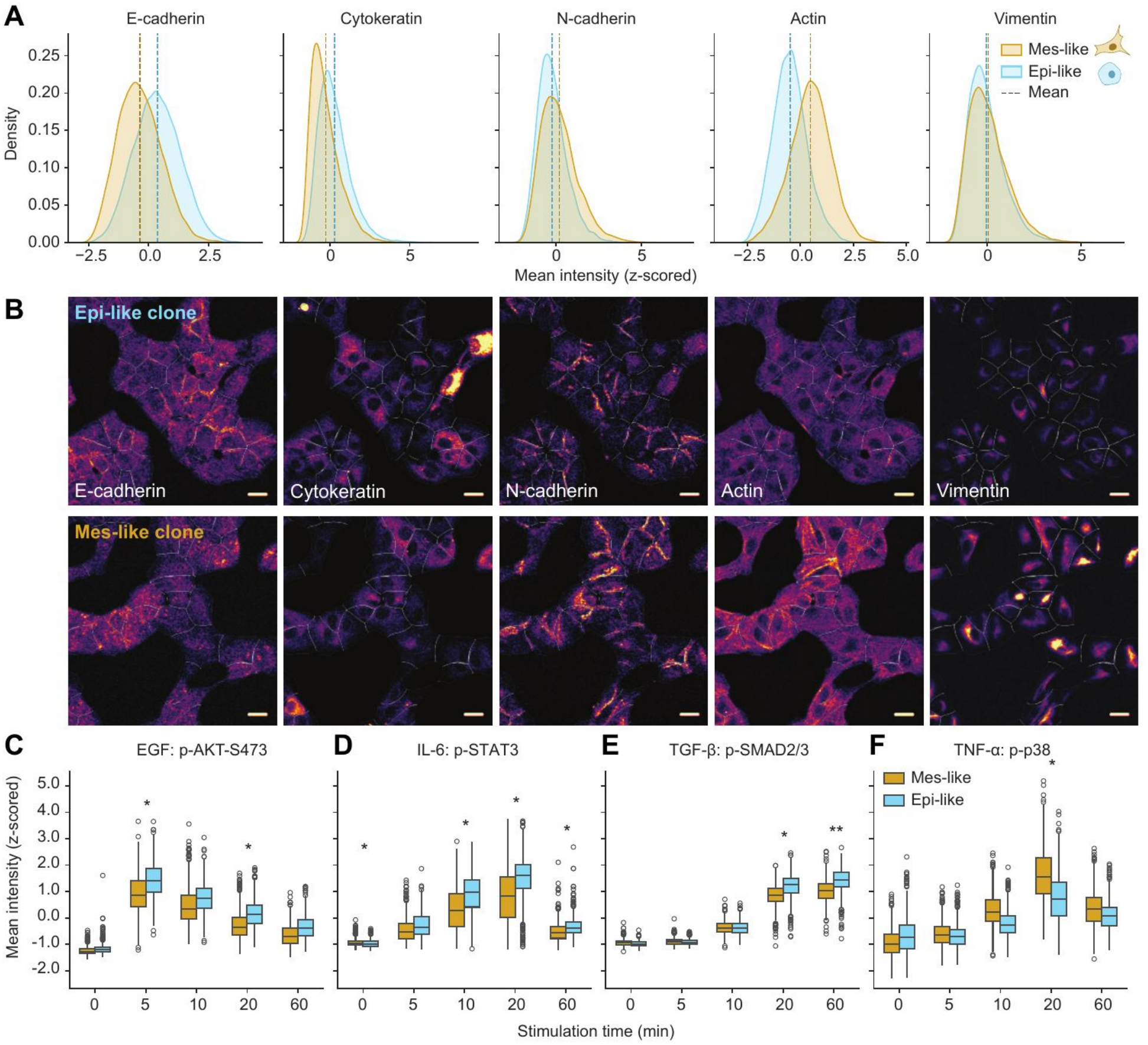
Clone-level E/M markers and signaling, related to Figures 1 and 3. (A) Distributions of EMT marker intensities in Epi-like and Mes-like clones. (B) Representative images. Scale bars, 20 µm. (C-F) Clone-level responses: p-AKT-S473 after EGF, p-STAT3 after IL-6, p-SMAD2/3 after TGF-β, and p-p38 after TNF-α.

**Figure S2.**
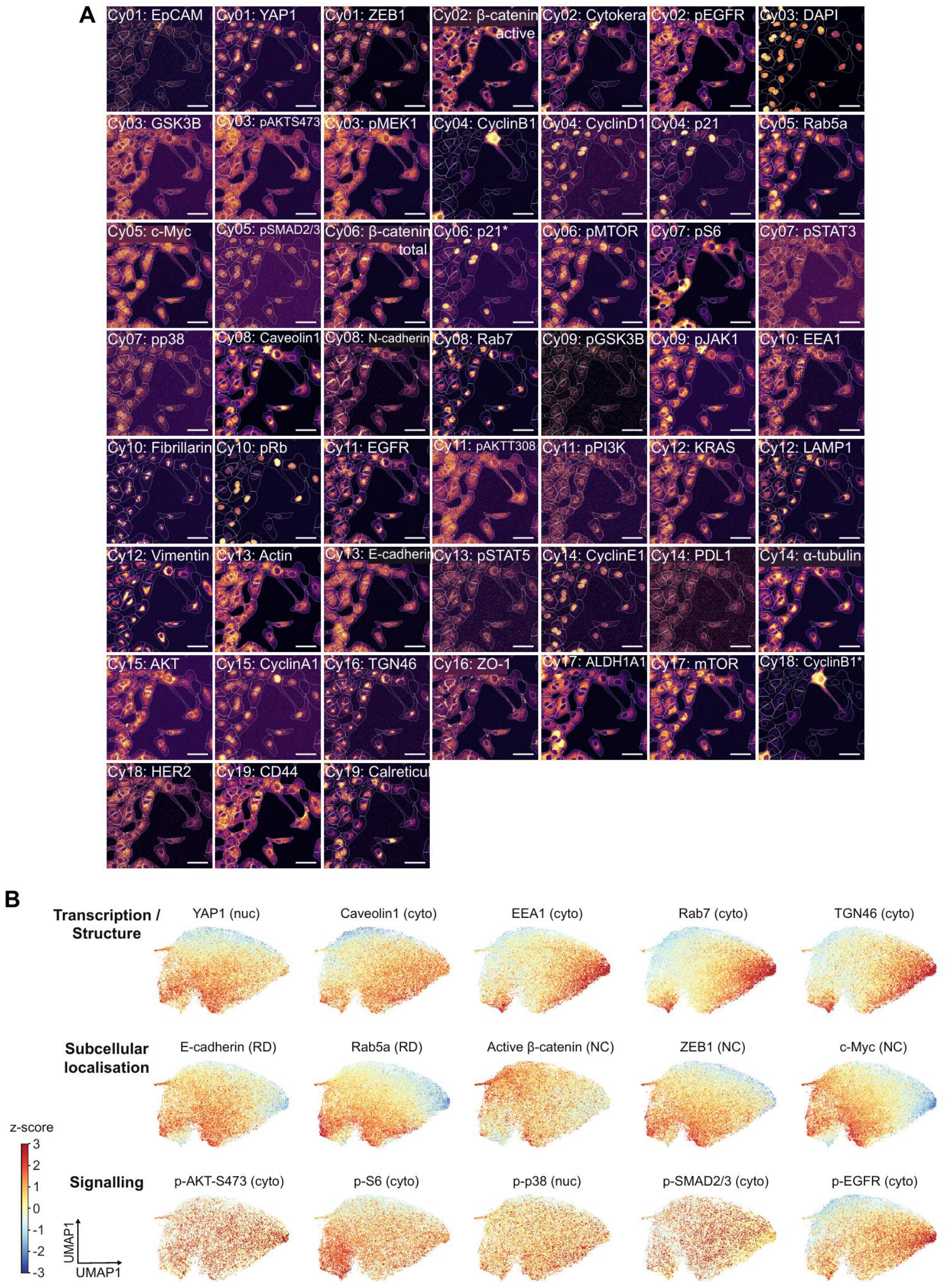
Marker panel and feature landscape, related to Figure 1. (A) Representative images of all 50 markers with segmentation outlines. Scale bars, 50 µm. (B) State landscape colored by additional stable features (transcription/structure and subcellular localization) and by selected signaling features. Intensities are log_2_-transformed and z-scored.

**Figure S3.**
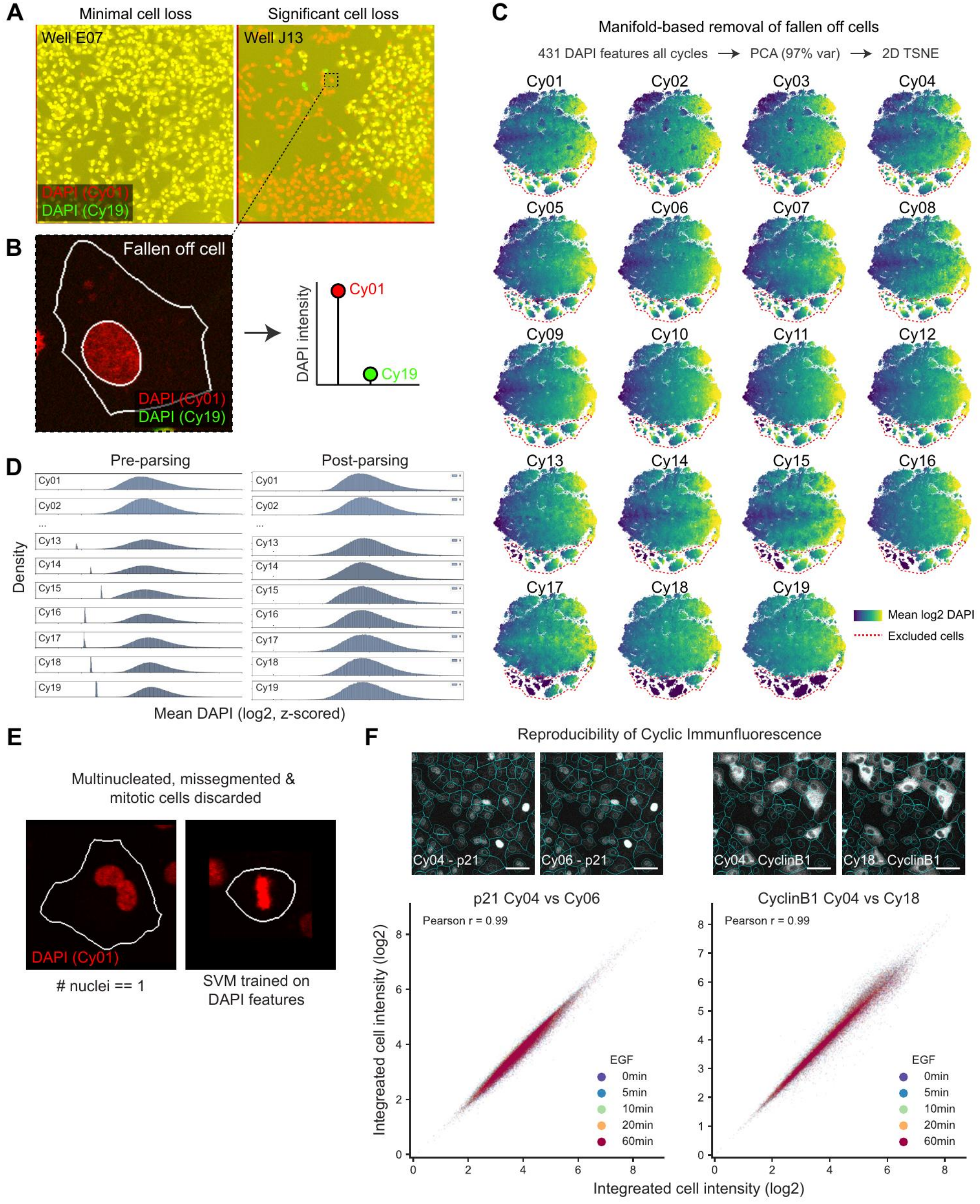
Quality control of the CycIF dataset, related to Figure 1. (A) Variable cell retention across wells after repeated washing. (B) A detached cell identified by DAPI loss between cycles 1 and 19. (C) t-SNE of 431 DAPI features across cycles; cells with DAPI loss were excluded. (D) DAPI intensity distributions per cycle before and after filtering. (E) Examples of excluded multinucleated, mis-segmented, and mitotic cells. (F) Concordance of p21 (cycles 4 and 6) and Cyclin B1 (cycles 4 and 18) labeled in separate rounds.

**Figure S4.**
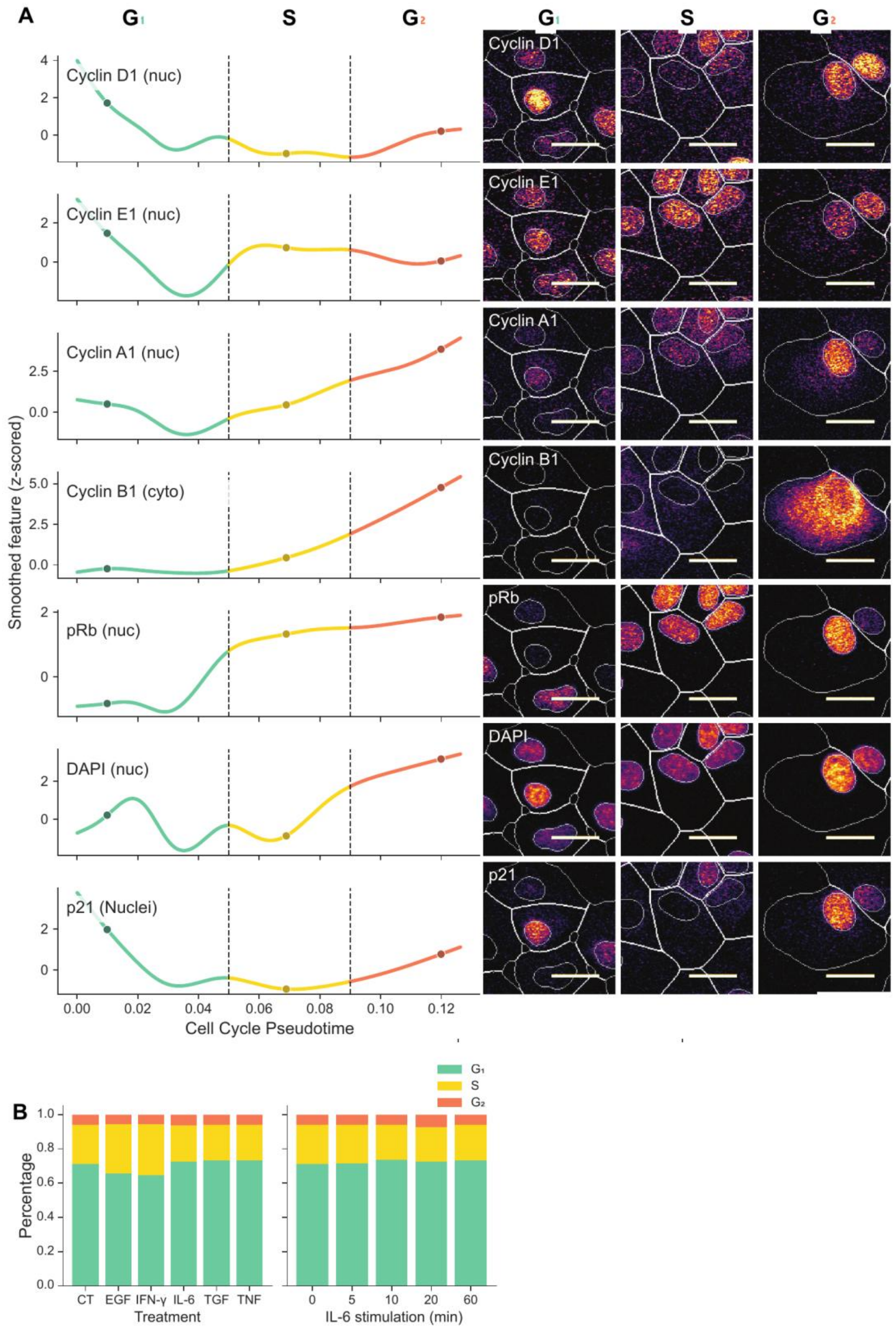
Cell cycle phase assignment, related to Figure 2. (A) Smoothed cell cycle marker trends along pseudotime; dashed lines mark the G_1_/S and S/G_2_ boundaries used to assign phase. Example nuclei were quantitatively selected at the pseudotime points indicated by circles on the line. Scale bars, 20 µm. (B) Cell cycle phase composition across stimuli and across IL-6 timepoints.

**Figure S5.**
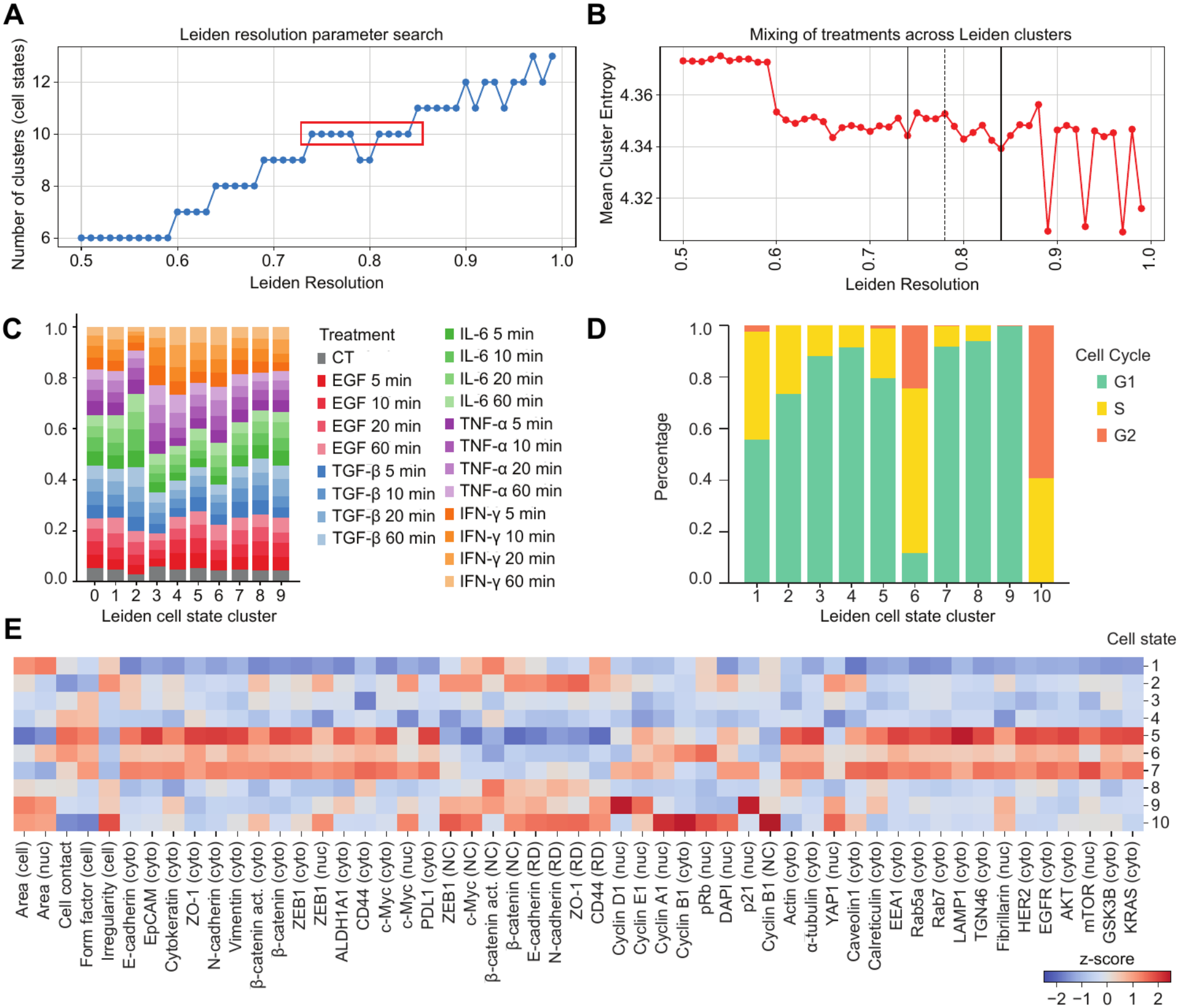
Robustness of cell state clusters, related to Figure 2. (A) Number of Leiden clusters across resolutions. (B) Treatment entropy across resolutions. (C) Stimulation conditions within each cluster. (D) Cell cycle composition of all ten states. (E) Mean state features for all ten states.

**Figure S6.**
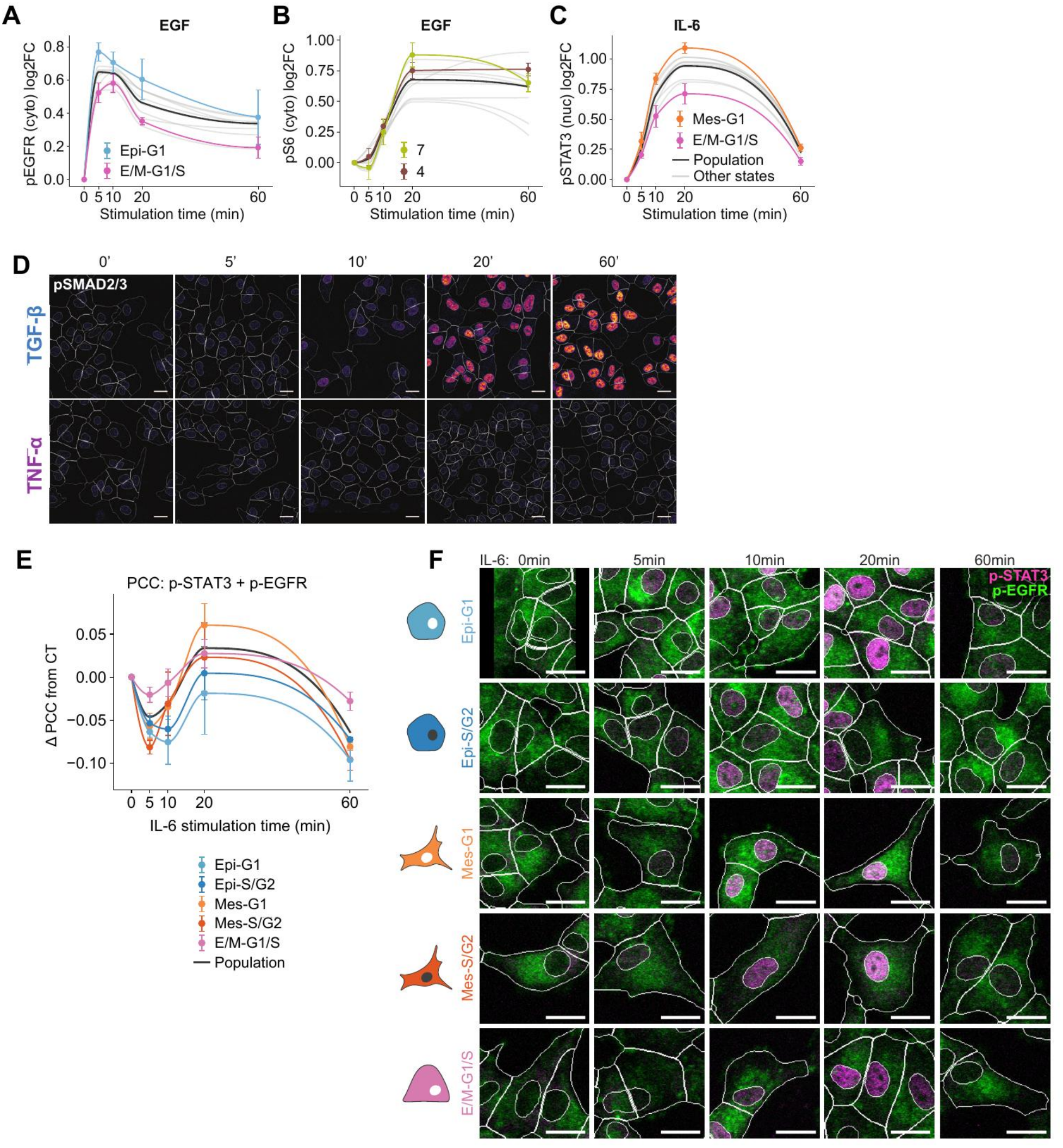
Additional state-resolved signaling, related to Figures 3 and 4. (A-C) Responses of selected states compared with the population: p-EGFR after EGF (A), p-S6 after EGF (B), and p-STAT3 after IL-6 (C). (D) Representative p-SMAD2/3 images after TGF-β and TNF-α. Scale bars, 20 µm. (E) Nuclear co-localization (ΔPCC) of p-EGFR and p-STAT3 after IL-6, by state. (F) Representative cells showing p-EGFR (green) and p-STAT3 (magenta) after IL-6. Scale bars, 20 µm.

**Figure S7.**
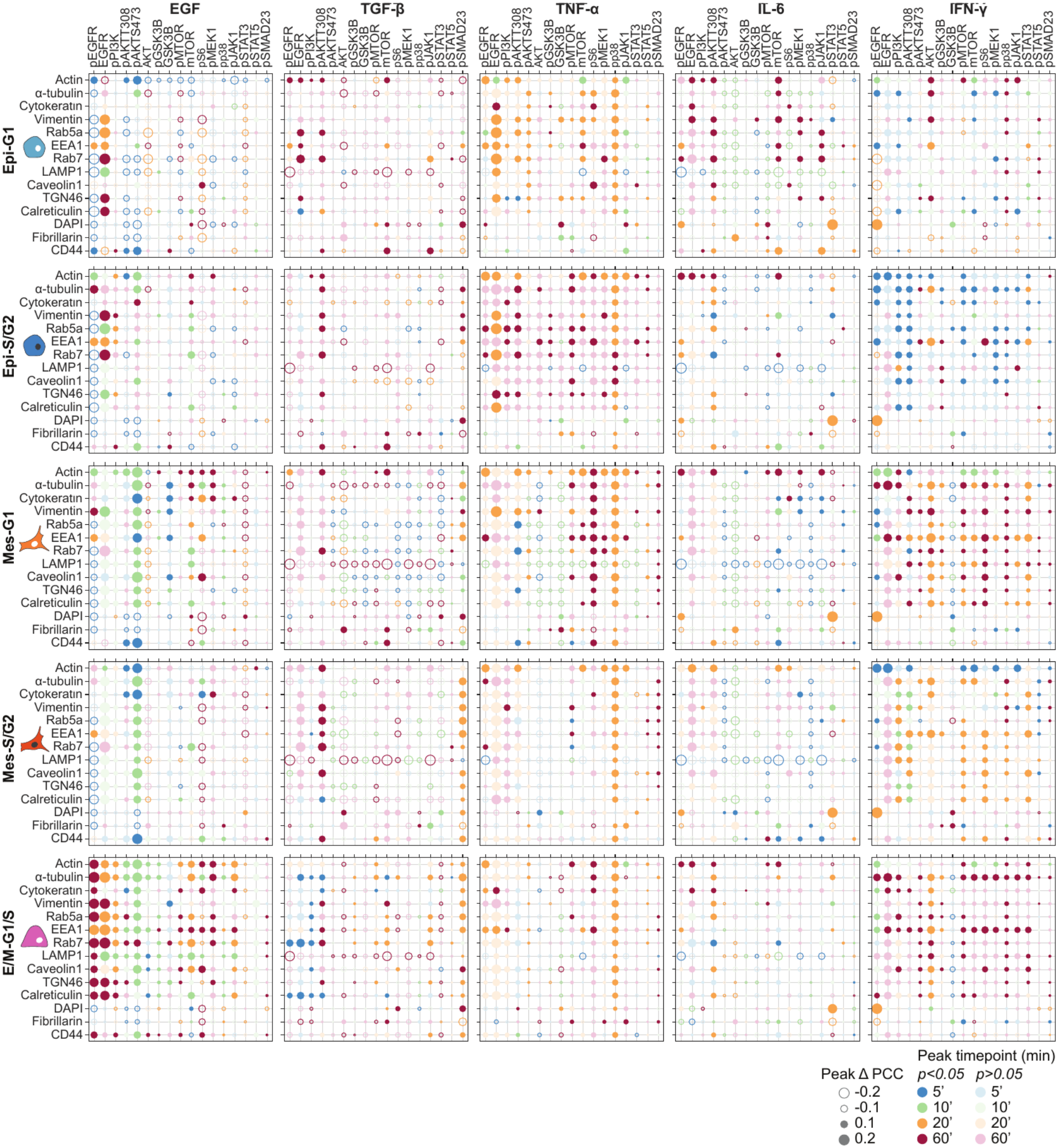
Subcellular co-localization of signaling by state, related to Figure 4. Peak ΔPCC between each phospho-signal and each subcellular marker, by state and stimulus.

**Figure S8.**
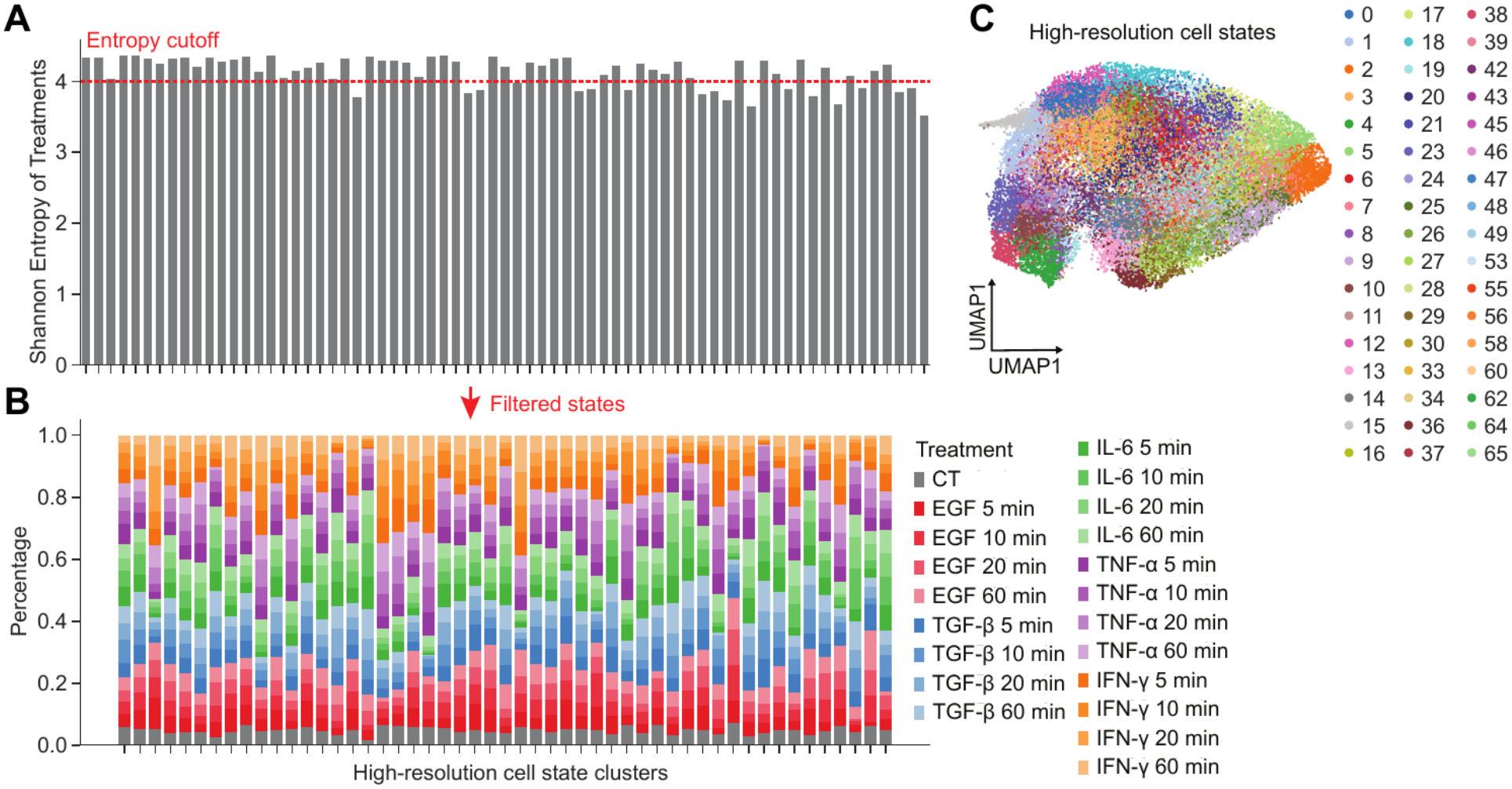
High-resolution states used for manifold alignment, related to Figure 6. (A) Treatment entropy of high-resolution clusters and exclusion threshold. (B) Treatment composition of high-resolution clusters. (C) High-resolution states on the state landscape.

**Figure S9.**
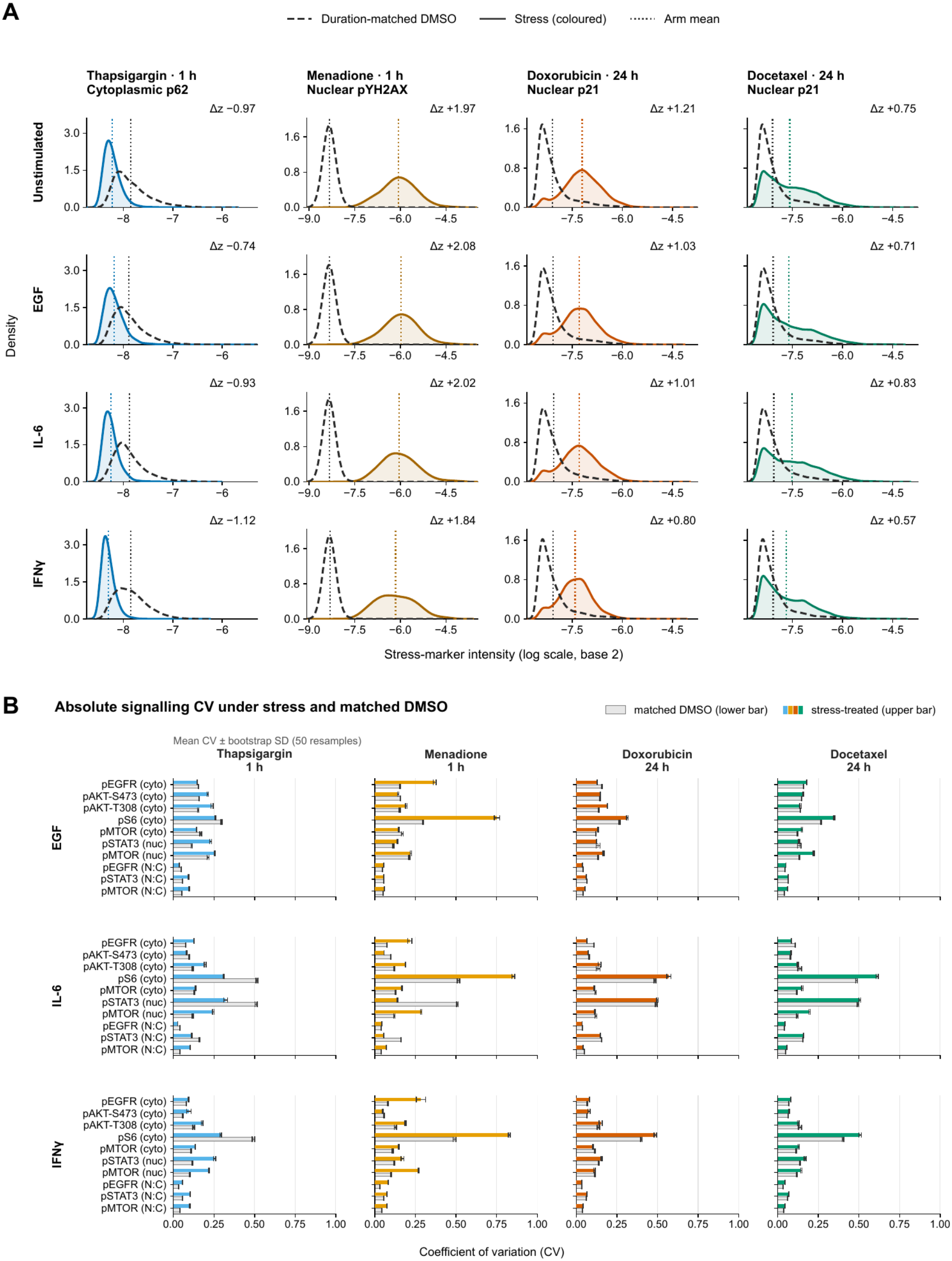
Stress-marker shifts and absolute signaling variability, related to Figure 7. (A) Distributions of the most strongly shifted stress marker for each stressor, by stimulus, compared with the duration-matched DMSO control. (B) Absolute CV of each signaling readout under stress and matched DMSO (mean ± SD over 50 bootstrap resamples).

**Figure S10.**
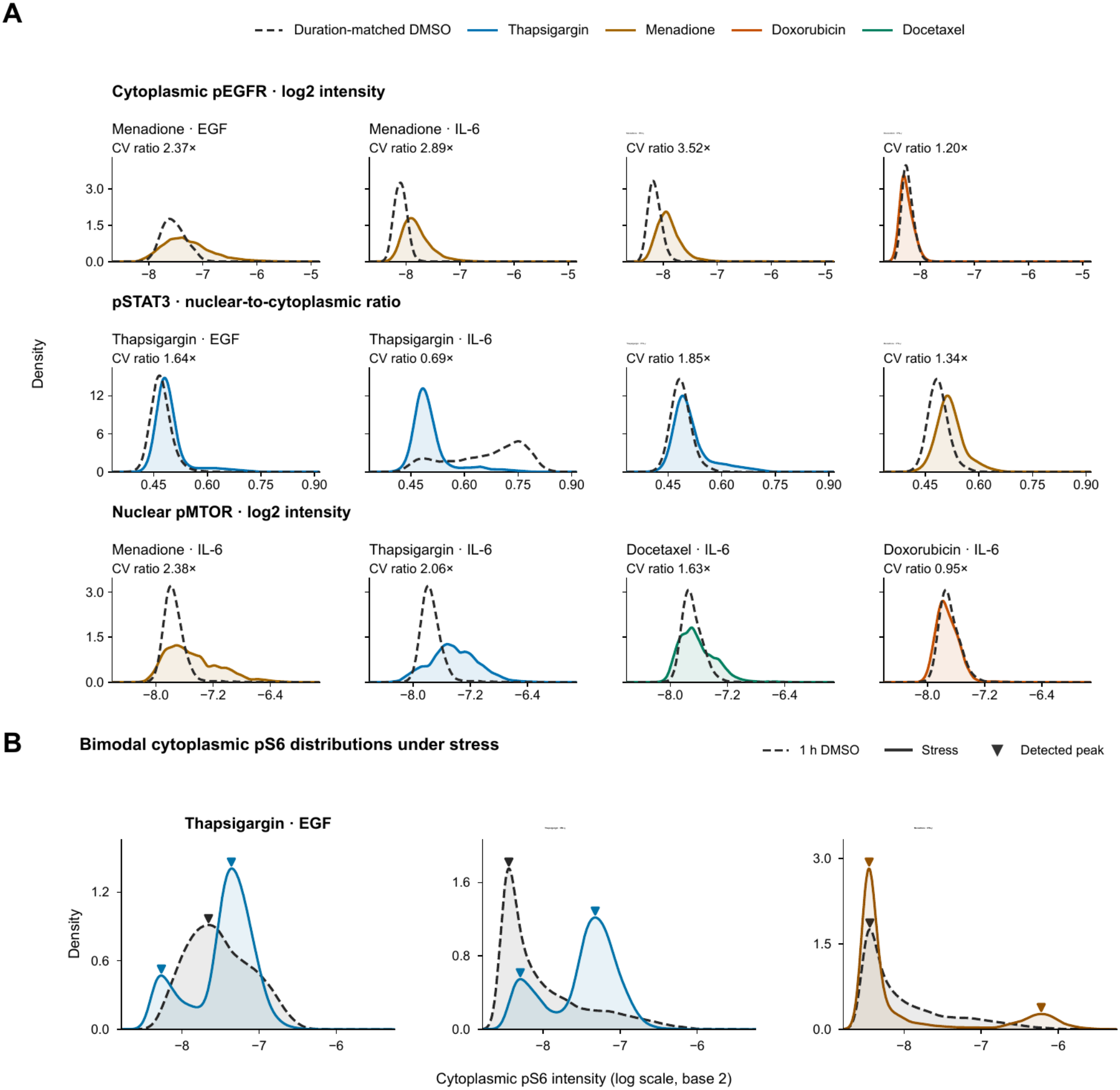
Example signaling distributions under stress, related to Figure 7. (A) Distributions of cytoplasmic p-EGFR, the p-STAT3 nuclear-to-cytoplasmic ratio, and nuclear p-mTOR under stress and DMSO for selected combinations, labeled with the CV ratio. (B) Bimodal cytoplasmic p-S6 distributions under stress, with detected peaks.

**Table S1.**
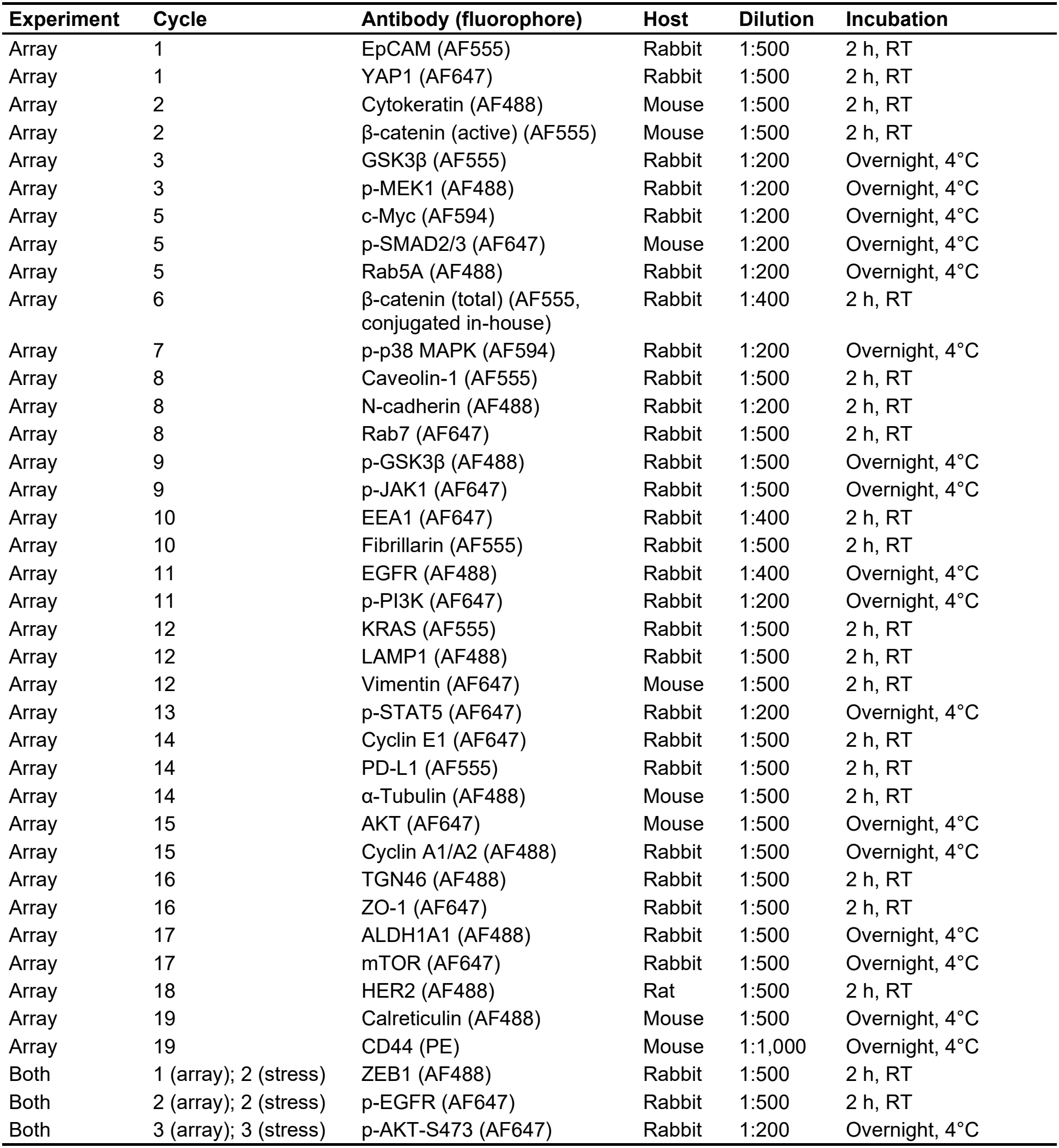
Antibodies used for CycIF, with dilutions and incubation conditions, related to STAR Methods. Experiment: Array, stimulation array only; Stress, stress experiment only; Both, the same antibody used in both experiments. Cycle, CycIF cycle in which each antibody was labeled; p21 and cyclin B1 were labeled in two array cycles to check concordance. Suppliers and catalog numbers are listed in the key resources table.

| **Experiment** | **Cycle** | **Antibody (fluorophore)** | **Host** | **Dilution** | **Incubation** |
|---|---|---|---|---|---|
| Array | 1 | EpCAM (AF555) | Rabbit | 1:500 | 2 h, RT |
| Array | 1 | YAP1 (AF647) | Rabbit | 1:500 | 2 h, RT |
| Array | 2 | Cytokeratin (AF488) | Mouse | 1:500 | 2 h, RT |
| Array | 2 | β-catenin (active) (AF555) | Mouse | 1:500 | 2 h, RT |
| Array | 3 | GSK3β (AF555) | Rabbit | 1:200 | Overnight, 4°C |
| Array | 3 | p-MEK1 (AF488) | Rabbit | 1:200 | Overnight, 4°C |
| Array | 5 | c-Myc (AF594) | Rabbit | 1:200 | Overnight, 4°C |
| Array | 5 | p-SMAD2/3 (AF647) | Mouse | 1:200 | Overnight, 4°C |
| Array | 5 | Rab5A (AF488) | Rabbit | 1:200 | Overnight, 4°C |
| Array | 6 | β-catenin (total) (AF555, conjugated in-house) | Rabbit | 1:400 | 2 h, RT |
| Array | 7 | p-p38 MAPK (AF594) | Rabbit | 1:200 | Overnight, 4°C |
| Array | 8 | Caveolin-1 (AF555) | Rabbit | 1:500 | 2 h, RT |
| Array | 8 | N-cadherin (AF488) | Rabbit | 1:200 | 2 h, RT |
| Array | 8 | Rab7 (AF647) | Rabbit | 1:500 | 2 h, RT |
| Array | 9 | p-GSK3β (AF488) | Rabbit | 1:500 | Overnight, 4°C |
| Array | 9 | p-JAK1 (AF647) | Rabbit | 1:500 | Overnight, 4°C |
| Array | 10 | EEA1 (AF647) | Rabbit | 1:400 | 2 h, RT |
| Array | 10 | Fibrillarin (AF555) | Rabbit | 1:500 | 2 h, RT |
| Array | 11 | EGFR (AF488) | Rabbit | 1:400 | Overnight, 4°C |
| Array | 11 | p-PI3K (AF647) | Rabbit | 1:200 | Overnight, 4°C |
| Array | 12 | KRAS (AF555) | Rabbit | 1:500 | 2 h, RT |
| Array | 12 | LAMP1 (AF488) | Rabbit | 1:500 | 2 h, RT |
| Array | 12 | Vimentin (AF647) | Mouse | 1:500 | 2 h, RT |
| Array | 13 | p-STAT5 (AF647) | Rabbit | 1:200 | Overnight, 4°C |
| Array | 14 | Cyclin E1 (AF647) | Rabbit | 1:500 | 2 h, RT |
| Array | 14 | PD-L1 (AF555) | Rabbit | 1:500 | 2 h, RT |
| Array | 14 | α-Tubulin (AF488) | Mouse | 1:500 | 2 h, RT |
| Array | 15 | AKT (AF647) | Mouse | 1:500 | Overnight, 4°C |
| Array | 15 | Cyclin A1/A2 (AF488) | Rabbit | 1:500 | Overnight, 4°C |
| Array | 16 | TGN46 (AF488) | Rabbit | 1:500 | 2 h, RT |
| Array | 16 | ZO-1 (AF647) | Rabbit | 1:500 | 2 h, RT |
| Array | 17 | ALDH1A1 (AF488) | Rabbit | 1:500 | Overnight, 4°C |
| Array | 17 | mTOR (AF647) | Rabbit | 1:500 | Overnight, 4°C |
| Array | 18 | HER2 (AF488) | Rat | 1:500 | 2 h, RT |
| Array | 19 | Calreticulin (AF488) | Mouse | 1:500 | Overnight, 4°C |
| Array | 19 | CD44 (PE) | Mouse | 1:1,000 | Overnight, 4°C |
| Both | 1 (array); 2 (stress) | ZEB1 (AF488) | Rabbit | 1:500 | 2 h, RT |
| Both | 2 (array); 2 (stress) | p-EGFR (AF647) | Rabbit | 1:500 | 2 h, RT |
| Both | 3 (array); 3 (stress) | p-AKT-S473 (AF647) | Rabbit | 1:200 | Overnight, 4°C |

**Table S2.** Cell state features with overlap scores and stable or responsive assignment, related to Figure 1. Provided as a separate Excel file.

| **Experiment** | **Cycle** | **Antibody (fluorophore)** | **Host** | **Dilution** | **Incubation** |
|---|---|---|---|---|---|
| Both | 4, 18 (array); 4 (stress) | Cyclin B1 (AF555) | Rabbit | 1:500 | 2 h, RT |
| Both | 4 (array); 4 (stress) | Cyclin D1 (AF647) | Rabbit | 1:500 | 2 h, RT |
| Both | 4, 6 (array); 6 (stress) | p21 Waf1/Cip1 (AF488) | Rabbit | 1:500 | 2 h, RT |
| Both | 6 (array); 5 (stress) | p-mTOR (eFluor 660) | Mouse | 1:500 | 2 h, RT |
| Both | 7 (array); 1 (stress) | p-S6 (RPS6) (AF647) | Rabbit | 1:500 | Overnight, 4°C |
| Both | 7 (array); 3 (stress) | p-STAT3 (AF488) | Rabbit | 1:200 | Overnight, 4°C |
| Both | 10 (array); 4 (stress) | p-Rb (AF488) | Rabbit | 1:500 | 2 h, RT |
| Both | 11 (array); 1 (stress) | p-AKT-T308 (AF555) | Rabbit | 1:500 | Overnight, 4°C |
| Both | 13 (array); 3 (stress) | Actin (AF555) | Rabbit | 1:500 | Overnight, 4°C |
| Both | 13 (array); 7 (stress) | E-cadherin (AF488) | Rabbit | 1:200 | Overnight, 4°C |
| Stress | 1 | p-γH2AX (AF488) | Rabbit | [dilution] | [incubation] |
| Stress | 2 | FMRP (AF555) | Rabbit | [dilution] | [incubation] |
| Stress | 5 | BCL2 (AF555) | Rabbit | [dilution] | [incubation] |
| Stress | 5 | Ki67 (AF488) | Rabbit | [dilution] | [incubation] |
| Stress | 6 | p16 (AF647) | Rabbit | [dilution] | [incubation] |
| Stress | 6 | p62 (AF555) | Rabbit | [dilution] | [incubation] |
| Stress | 7 | p-p53 (AF647) | Mouse | [dilution] | [incubation] |

